# Formation of Pbp1-containing stress granules is crucial for respiratory complex biogenesis and mitochondrial function

**DOI:** 10.64898/2026.12.16.774682

**Authors:** Michelle Grace Acoba, Yu-San Yang, Benjamin M. Sutter, Sina Ghaemmaghami, Benjamin P. Tu

## Abstract

When cells encounter heightened energy demand, adaptive programs recalibrate mitochondrial respiratory output. Understanding of how these early responses are set in motion, particularly during acute challenges like metabolic transitions, remains far from complete. Using *Saccharomyces cerevisiae*, we show that yeast ataxin-2 (Pbp1), an RNA-binding protein linked to biomolecular condensates, sustains mitochondrial health during respiratory growth by limiting the clearance of complex IV subunits and assembly factors, supporting the shift to oxidative metabolism. Switching cells from glucose to the non-fermentable carbon source lactate triggers the transient assembly of Pbp1 condensates. These lactate-induced granules colocalize with a subset of stress granule markers, are in close association with mitochondria, and are enriched for translational regulators. Pbp1 loss as well as mutations in its low-complexity domain that impair granule assembly and disassembly are incompatible with mitochondrial import defects. We propose that dynamic Pbp1 condensates help coordinate mitochondrial biogenesis during metabolic transitions.

**HIGHLIGHTS:**

- Pbp1 sustains the levels of proteins required for effective oxidative metabolism and mitochondrial function, including complex IV subunits and assembly factors.
- Transient Pbp1 condensates form in close association with mitochondria in response to the metabolic switch from glucose-to-lactate.
- The Pbp1 low-complexity domain and a functional mitochondrion are needed for efficient lactate-induced granules assembly.
- Pbp1 mutations leading to disrupted granule dynamics show a synthetic respiratory growth defect with compromised mitochondrial import due to Tom70/71 loss.

## INTRODUCTION

The ability to adapt oftentimes dictates survival or demise. From cells to organisms, fluctuating environmental conditions are a constant obstacle, and various mechanisms must be set in action to achieve homeostasis. The yeast *Saccharomyces cerevisiae* has been central in understanding how nutrient availability is sensed and how this is coordinated with growth or stress response activation (Conrad et al., 2014). One type of nutritional stress encountered by yeast is deprivation of glucose, its preferred carbon and energy source (Rolland et al., 2002). Under this condition, rapid transcriptional, translational and metabolic rewiring allow for a transition from fermentative to respiratory growth (Ashe et al., 2000; Broach, 2012; DeRisi et al., 1997; Galdieri et al., 2010; Kayikci and Nielsen, 2015). In the absence of glucose and/or in the presence of a non-fermentable carbon source, cellular priorities switch from proliferating as fast as possible to synthesizing the protein and lipid building blocks needed to construct more mitochondria.

Mitochondrial membrane building, however, is no easy feat. In terms of mitochondrial proteins, ∼99% of around 1,000 are encoded in the nucleus, translated on cytosolic ribosomes, and routed to one of several import pathways depending on their ultimate destination (Pfanner et al., 2019). While the translocation modes across the outer and inner mitochondrial membranes that utilize multi-subunit import machineries are well-studied, sorting and targeting mechanisms of the corresponding mitochondrial mRNAs and protein precursors are far less clear (Avendano-Monsalve et al., 2020; Bykov et al., 2020). Post-translational, co-translational, and mRNA targeting to the outer mitochondrial membrane have all been described (Becker et al., 2019; Kvasov and Bykov, 2026; Sharma and Fazal, 2024), but the molecular determinants of pathway choice and the factors that recognize them are understudied.

Recent research has documented the significance of non-mitochondrial quality control systems for the biogenesis of mitochondrial proteins. For instance, cytosolic chaperones recognize certain mitochondrial precursors and subsequently direct them to the import receptors at the mitochondrial surface, preventing premature folding and aggregation (Drwesh et al., 2022; Hoseini et al., 2016; Young et al., 2003). Furthermore, dysfunctional mitochondrial import pathways that lead to the cytosolic accumulation of mitochondrial precursor proteins have been demonstrated to regulate the ubiquitin-proteasome system as well as the cytosolic chaperone network and translation machinery to mitigate deleterious consequences (Wang and Chen, 2015; Wrobel et al., 2015). Despite these advances, spatial coordination of these triage decisions in the early parts of mitochondrial protein biogenesis remains poorly defined.

Pbp1 (poly(A) binding protein-binding protein), the yeast ortholog of mammalian ataxin-2, is a cytosolic, intrinsically disordered RNA-binding protein implicated in various aspects of RNA metabolism and post-transcriptional regulation (Mangus et al., 1998; Mangus et al., 2004). Pbp1 can also localize to biomolecular condensates during stress conditions, termed “stress granules” (Swisher and Parker, 2010). Additionally, we previously uncovered its role as a negative regulator of TORC1 signaling and a requirement for autophagy that depends on its phase separation capacity during methionine-deprived respiratory growth (Yang et al., 2019). Interestingly, Pbp1 overexpression can rescue cell death caused by inefficient mitochondrial protein import and clogging of the translocation machinery (Dunn and Jensen, 2003; Wang and Chen, 2015), and Pbp1 deletion results in slow growth in non-fermentable carbon sources and an increased propensity for forming petite colonies—cells that lost their mitochondrial DNA—after a prolonged period in stationary phase (Tuong Vi et al., 2021; van de Poll et al., 2023; Yang et al., 2019).

In this study, we show how this cytosolic protein, Pbp1, supports mitochondrial function during respiratory growth in lactate by preventing the clearance of cytochrome *c* oxidase, or complex IV, subunits and assembly factors, thereby sustaining their proper protein levels, and enabling the transition to oxidative metabolism. Moreover, we demonstrate that the metabolic shift from media containing glucose to media containing lactate promotes the transient assembly of Pbp1 condensates. These lactate-induced Pbp1 granules colocalize with a subset of stress granule markers like Pab1, and are in close interaction with mitochondria and contain proteins associated with translational regulation. Truncation of Pbp1’s low complexity domain, or other mutations that impair the timely and dynamic assembly and disassembly of these granules, exacerbates growth defects linked with mitochondrial import problems. Our findings reveal a role for dynamic Pbp1 condensates in coordinating mitochondrial adaptation during metabolic stress, highlighting the importance of membrane-bound and membraneless organelle interactions during the initial stages of mitochondrial protein biogenesis.

## RESULTS

### Pbp1 regulates an autophagy-independent, selective protein clearance during respiratory growth

In an unbiased screen for uncharacterized autophagy regulators that are necessary during respiratory growth settings (i.e. switching from rich to minimal medium containing the non-fermentable carbon source lactate), we previously identified Pbp1, the yeast ortholog of ataxin-2 (Wu and Tu, 2011) (add Yang et al., 2019). Under the mentioned setup, one cellular adaptation strategy involves Pbp1 triggering autophagy, a process that degrades cytoplasmic contents for macromolecule recycling (Wullschleger et al., 2006), through the repression of TORC1 signaling (Yang et al., 2019). As a result, cells lacking Pbp1 exhibit hyperactive TORC1 and escape autophagy. We first sought to determine whether, in this process, Pbp1 regulates proteome-wide protein clearance rates (*k_clr_*), influenced by rates of degradation (*k_deg_*) and cell division (*k_div_*) (Figure 1A). To this end, we employed a dynamic stable isotope labeling of amino acids in culture (dSILAC) approach upon nutritional stress (Ong et al., 2002; Welle et al., 2016). To determine the effects of fermentative versus respiratory conditions on *k_clr_*, WT or *Δpbp1* cells were grown in media containing glucose or lactate, respectively (Table S1; see Methods for the kinetic model used). Cells were first cultured in synthetic complete media (SC) with glucose or lactate containing labeled arginine/lysine, then switched to minimal media (S) with glucose or lactate, supplemented with unlabeled arginine/lysine. Throughout the time-course, labeled proteins were cleared and displaced by unlabeled proteins, which then accumulated (Figure 1B). In our dSILAC analysis, approximately 4,500 and 3,500 proteins were detected and quantified in at least one time point in SCGlucose-to-SGlucose and SCLactate-to-SLactate, respectively (Tables S2A-S2B).

**Fig 1.**
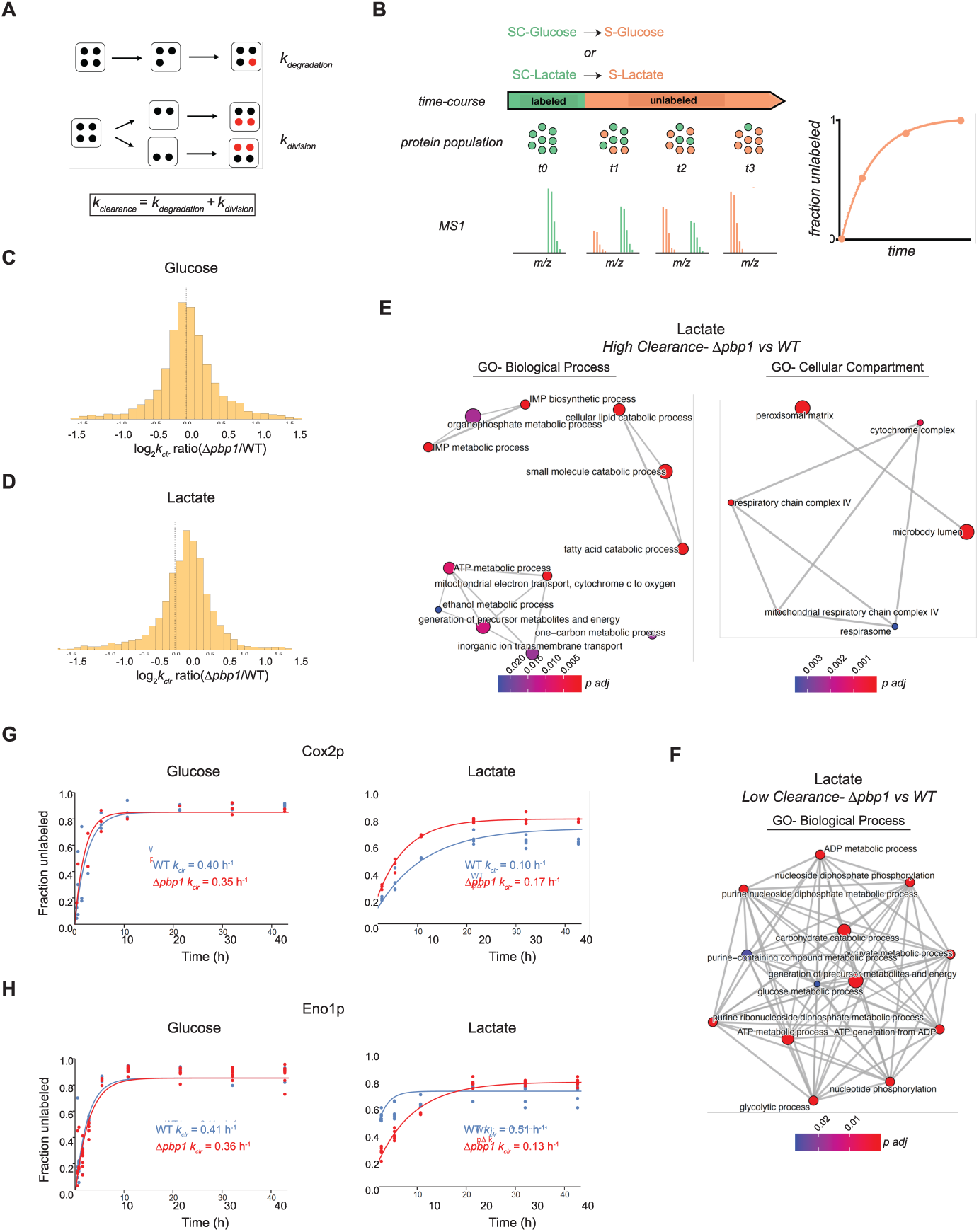
Pbp1 loss leads to selective clearance of proteins involved in oxidative metabolism. (A) Two modes of protein clearance. Total rate of protein clearance (*k_clearance_*) is determined by both the rate of protein degradation (*k_degradation_*) and rate of cell division (*k_division_*). Squares represent cells. Black and red circles represent old and newly synthesized proteins, respectively. (B) Dynamic stable isotope labeling in cell culture (dSILAC). WT or *Δpbp1* cells were grown in synthetic complete media (SC) with glucose or lactate, supplemented with ^13^C_6_ arginine/^13^C_6_ lysine, then shifted to minimal media (S) with glucose or lactate, supplemented with unlabeled arginine/lysine. Throughout the time-course, labeled proteins (*orange*) are cleared and replaced by unlabeled proteins (*green*). The disappearance of the fraction of labeled proteins is assessed at the MS1 level. Curves for the fraction of unlabeled peptides through time are fitted to exponential equations to acquire rate constants. (C, D) Comparison of protein clearance rates *(k_clr_)* in WT or *Δpbp1* cells grown in glucose-(C) or lactate-(D) containing media. For the log_2_*k_clr_* between *Δpbp1* and WT, a normal distribution was determined in glucose whereas the distribution was skewed to the right in lactate. (E, F) Gene Ontology (GO) enrichment analysis of changes in *k_clr_* in cells grown in lactate. GO terms overrepresented for proteins with faster clearance (E) or slower clearance in *Δpbp1* compared to WT (F). (G, H) Kinetics of fraction unlabeled for peptides of Cox2 (G), a respiratory complex subunit, and Eno1 (H), a glycolytic enzyme. These curves were used to determine the *k_clr_* of Cox2 and Eno1 in WT and *Δpbp1* grown in glucose- or lactate-containing media.

Since *k_div_* of WT and *Δpbp1* cells were similar in glucose and lactate (Figure S1A), we hypothesized that *k_clr_* would be primarily driven by *k_deg_*. In glucose, we observed a normal distribution for the log_2_*k_clr_* ratios between *Δpbp1* and WT, consistent with the notion that most proteins are cleared at similar rates in these two strains (Figure 1C). In lactate, however, the distribution was skewed to the right (Figure 1D). This suggests that although many protein classes are cleared more slowly in *Δpbp1*, consistent with the ability of these cells to bypass autophagy (Yang et al., 2019), some proteins are unexpectedly cleared faster. Our findings imply that the accelerated clearance without Pbp1 may be mediated by an autophagy-independent, respiration-associated mechanism.

We next interrogated whether specific groups of proteins were selectively degraded in cells lacking Pbp1 during respiratory growth. Gene Ontology (GO)-Biological Processes terms relating to oxidative metabolism (i.e., ATP generation in the mitochondrion, fatty acid/lipid catabolism, IMP biosynthesis) were enriched among proteins that were cleared more quickly in *Δpbp1* (Figure 1E). In terms of cellular compartments, this group mainly included proteins found in the microbody lumen, peroxisome, and mitochondrion, specifically within the respiratory complex IV (CIV) (Figure 1E). An example from this group is Cox2p (Figure 1G). Notably, proteins involved in glycolytic processes (Figure 1F), like Eno1p (Figure 1H), were among those cleared more slowly in *Δpbp1*. These findings emphasize the role of Pbp1 in maintaining the levels of proteins crucial for the cell’s oxidative metabolic function.

### Pbp1 maintains Complex (CIV) levels to promote mitochondrial function

Among the oxidative metabolism-related proteins that showed increased clearance in *Δpbp1*, the subunits and assembly factors of CIV caught our attention. Several lines of evidence link Pbp1 to mitochondrial homeostasis (Dunn and Jensen, 2003; McNamara et al., 2024; Wang and Chen, 2015). More recently, we found that upon loss of Pbp1, yeast formed considerably more petite colonies after an extended period of stationary phase, suggesting a higher likelihood to lose mitochondrial DNA (mtDNA) compared to WT (Yang et al., 2019). Also, *Δpbp1* cells grew slower than WT when lactate was supplied, a condition when yeast depends on mitochondrial energy production, indicating compromised mitochondrial health (van de Poll et al., 2023).

To further delve into the role of Pbp1 in CIV function, we assessed the protein levels of select CIV subunits (Figure 2A). When comparing *Δpbp1* with WT, the steady-state amounts of mitochondrially-encoded CIV subunits (Cox1p, Cox2p, Cox3p) were significantly reduced in both glucose- and lactate-containing media. Pbp1 contains a low complexity domain (LCD) at its C-terminus which we previously identified as essential for its ability to self-associate into higher-order assemblies *in vitro* and during respiration under methionine deprivation (Kato et al., 2019; Yang et al., 2019). The role of Pbp1 in maintaining CIV integrity depends on its LCD, as removal of this region (Pbp1ΔLCD) phenocopied *PBP1* deletion. Notably, the level of the nuclear-encoded CIV subunit Cox4p was minimally affected. Controls such as Por1p, an outer mitochondrial protein, and Atp2, a Complex V subunit, showed similar levels across all three strains. Hence, based on their genome of origin, CIV subunits show differential sensitivity to the absence Pbp1 or to the truncation of its LCD.

**Fig 2.**
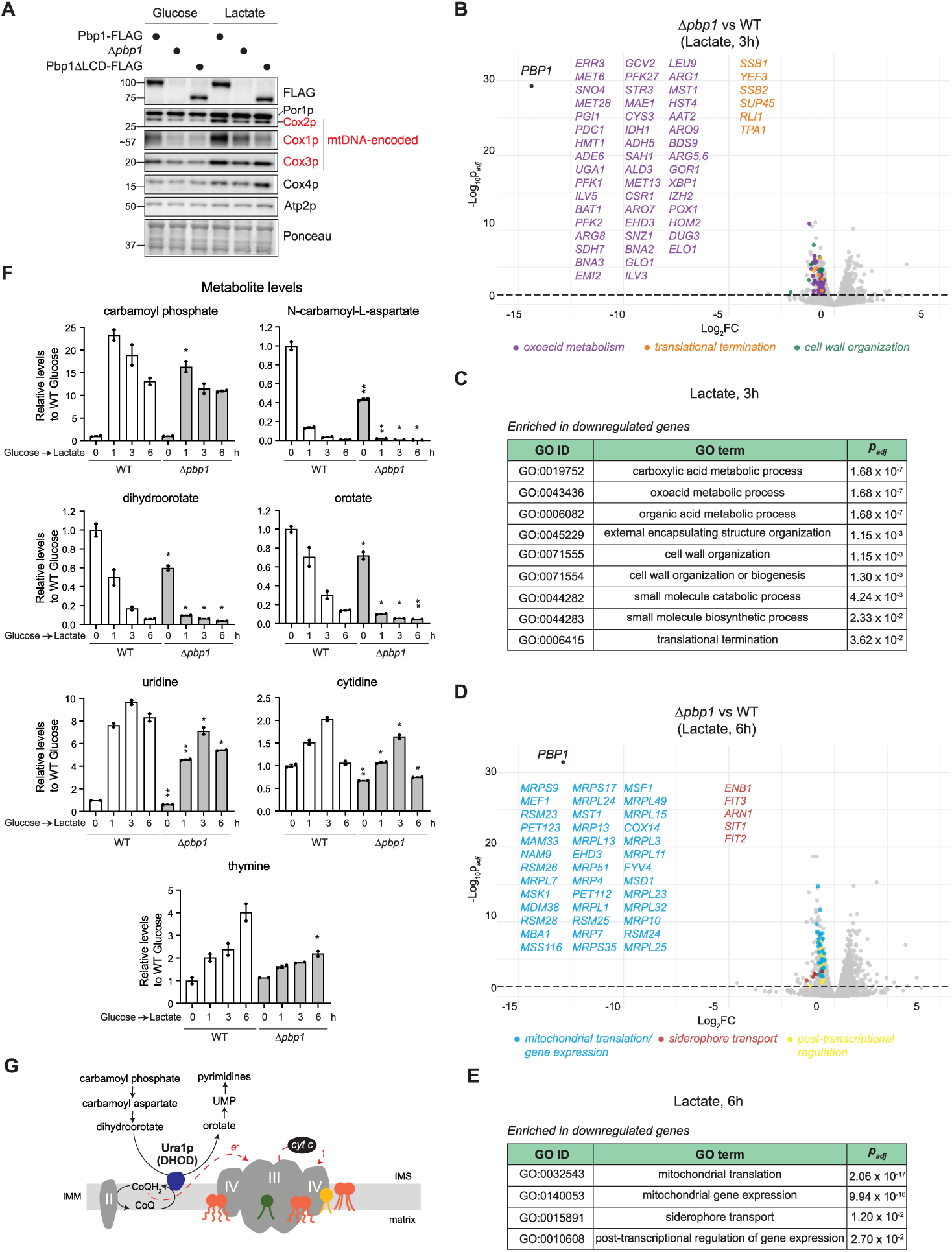
Absence of Pbp1 results in respiratory chain impairments evidenced at the protein, transcript, and metabolite levels. (A) Immunoblotting for select mitochondrial proteins in cell extracts from the indicated strains grown in glucose or switched to lactate for 6h. Cox1p-Cox3p are mtDNA-encoded proteins. Cox4p, Atp2p and Por1 are nuclear-encoded proteins. Ponceau stain served as a loading control. (B, D) Transcriptomic analysis of *Δpbp1* compared to WT cells switched from media with glucose to lactate for 3 h (B) or 6 h (D). Subsets of differentially expressed genes are indicated. (C, E) Gene ontology (GO) enrichment analysis of genes downregulated in *Δpbp1* versus WT cells 3 h (C) or 6h (D) post glucose-to-lactate shift. (F) Levels of metabolites in the pyrimidine biosynthetic pathway in WT and *Δpbp1* cells upon growth in glucose or shift to lactate for the indicated durations. (G) Coupling of *de novo* pyrimidine biosynthesis to mitochondrial respiratory chain function. Connection is through Ura1p (DHODH), an inner mitochondrial membrane protein that coordinates orotate synthesis with CoQ reduction.

Why might the mtDNA-encoded, catalytic core-forming CIV subunits be more susceptible to impairment in Pbp1 function? Because CIV is the sole respiratory complex that utilizes copper (Cu) as a prosthetic group, with two of the mtDNA-encoded subunits—Cox1p and Cox2p—serving as Cu centers (Cobine et al., 2021), we examined whether Pbp1 deficiency affects Cu homeostasis. Total intracellular Cu levels, measured by inductively coupled mass spectroscopy (ICP-MS), revealed that *Δpbp1* cells have decreased Cu abundance relative to WT when grown in lactate- but not glucose-containing media (Figure S2A). The other metal ions quantified showed no significant changes in concentration between WT and *Δpbp1* cells. To determine whether the Cu level reduction in *Δpbp1* is the main cause of the CIV deficiency and mitochondrial dysfunction, we grew cells in lactate-containing medium with or without the Cu ionophore elesclomol (ES), which has been previously demonstrated to rescue Cu levels in cellular models of Cu insufficiency (Soma et al., 2018). ES treatment partially restored Cox1p-3p subunit levels in *Δpbp1* and Pbp1*Δ*LCD cells (Figure S2B). However, it did not improve growth in respiratory media (Figure S2C). These findings suggest that diminished Cu cannot fully account for all mitochondrial impairments upon Pbp1 loss and is potentially a secondary consequence of the CIV defect.

### Loss of Pbp1 impairs transcriptional reprogramming required for mitochondrial translation and metabolic adaptation

We next asked whether the decreased steady-state levels of mtDNA-encoded CIV proteins result from changes in the transcription profile of cells lacking Pbp1. To address this, we performed RNA-sequencing of WT and *Δpbp1* cells grown to logarithmic phase in glucose-containing minimal media (Figures S2D-S2F), or after 3 and 6 hours of growth following a media switch from glucose- to lactate-containing minimal media (Figures 2B-2E). As expected, growth of yeast in glucose represses the expression of most mitochondrial genes, as glycolysis is the preferred route for energy generation. When switched from glucose to a nonfermentable carbon source-containing media, yeast extensively reprograms gene expression (DeRisi et al., 1997; Roberts and Hudson, 2006).

In WT, most transcripts for respiratory complex (RC) subunits were induced upon switching to lactate, demonstrating a characteristic expression pattern (Figure S2D). Gene Ontology analysis of differentially abundant transcripts in glucose revealed that biological processes such as mitochondrial translation/gene expression, response to oxidative stress, and cytochrome complex assembly were most downregulated in *Δpbp1* compared to WT (Figures S2E-S2F). When switching to lactate for 3 h, transcripts involved in oxoacid metabolism, translation termination, and cell wall biogenesis were among the most enriched gene sets that were reduced significantly in *Δpbp1* (Figures 2B-2C). After 6 h in lactate, there was a significant enrichment of mitochondrial translation/gene expression-related transcripts among the downregulated mRNAs in *Δpbp1*, together with siderophore transport and post-transcriptional regulation of gene expression (Figures 2D-2E). Across all conditions, the significantly upregulated genes did not cluster into any specific biological process at the set statistical threshold. Overall, the transcriptome of *Δpbp1* cells is characterized by defects in metabolic- and mitochondrial biogenesis-related transcripts. During adaptation to respiratory growth, Pbp1 loss causes an early transcriptional response indicating inefficient metabolite utilization, followed by a later response indicative of failure to activate mitochondrial translation. The substantial reduction of transcripts coding for mitoribosomal subunits in both glucose and 6 h post-lactate switch conditions, in addition to the faster protein clearance of several CIV subunits and assembly factors (Figures 1E and 1G, Table S1), is consistent with the reduced levels of mtDNA-encoded CIV proteins in cells lacking Pbp1 (Figure 2A).

### *PBP1* deletion impairs metabolite profiles reflecting a defective mitochondrial respiratory complex

To investigate how *PBP1* deletion impacts cellular metabolism, we performed metabolic profiling using liquid chromatography-mass spectrometry (LC-MS) of WT and *Δpbp1* cell extracts. We used cells that were either in exponential growth in glucose-containing media or grown for various durations post-switch to lactate-containing media. Under this setup, Pbp1 loss resulted in only a few significant changes in metabolite abundance out of the 173 metabolites detected (Figure S2G). Notably, we noticed two metabolites that were consistently reduced in the absence of Pbp1 regardless of growth conditions: geranyl diphosphate, an essential precursor for sterol biosynthesis that supports membrane functions (Daum et al., 1998; Dulaney et al., 1954), and N-carbamoyl-L-aspartate, an intermediate in pyrimidine generation (Lollier et al., 1995). Additionally, in lactate-grown cells, levels of xanthurenic acid (involved in tryptophan metabolism), N-acetyl-putrescine, (a modified polyamine), and orotate (the product of the rate-limiting step in pyrimidine biosynthesis) (Lacroute, 1968; Liu et al., 2005; Shin et al., 1991) were decreased in *Δpbp1* cells. Furthermore, compared to WT, *Δpbp1* cells had less citrate in glucose but more of this metabolite after 6 h of growth in lactate. The effect of these changes in citrate concentrations is not apparent, as other TCA cycle metabolites remained unaffected in the absence of Pbp1.

D*e novo* pyrimidine biosynthesis, which occurs in the mitochondrion, appeared to be obstructed in *Δpbp1*. This is indicated by the significantly reduced levels of pathway intermediates as well as the nucleotide products (Figure 2F). However, pyrimidine supplementation did not rescue the complex IV subunit protein level reduction and the defective respiratory growth observed in *Δpbp1* (Figures S2H-S2I). Since the activity of the key enzyme Ura1p (or dihydroorotate dehydrogenase, DHODH) depends on a functional oxidative phosphorylation (Boukalova et al., 2020), the observed pyrimidine deficiency is consistent with a primary defect in respiratory complex caused by the absence of Pbp1 (Figure 2G) but is only one of the contributors to the mitochondrial health deficiency of *Δpbp1* cells.

### Metabolic shift from glucose to lactate promotes transient assembly of Pbp1 condensates

Pbp1 is a well-documented cytosolic protein and component of stress granules in yeast (Swisher and Parker, 2010). Although we have so far demonstrated that Pbp1 is critical for robust adaptation during the fermentative-to-respiratory switch conditions, whether this function is related to its capacity to form biomolecular condensates remains uncharacterized. We therefore further explored the role and dynamics of Pbp1 during metabolic shifts. We asked whether Pbp1 forms condensates during the metabolic switch from glucose to lactate. Using fluorescence microscopy, we found that the endogenously GFP-tagged Pbp1 (Pbp1-GFP) was diffusely localized in the cytosol during growth in glucose. In contrast, shifting the cells to lactate promoted rapid assembly of Pbp1-GFP into distinct foci (Figure 3A). At 0.75 h, ∼70% of cells formed Pbp1-GFP foci, followed by a subsequent decline to ∼50% and ∼25% at 1.5 h and 3 h, respectively (Figure 3B). The appearance of these Pbp1 assemblies indicates a unique dynamic response to the metabolic shift from glucose to lactate rather than a general consequence of growth in lactate, as they were absent in cells continuously grown in lactate (Figure S3A). During logarithmic growth, Pbp1-GFP localization also appeared more homogeneous in glucose than in lactate (Figure S3A), suggesting a difference in physical properties beyond the presence or absence of distinct, microscopically visible punctae.

**Fig 3.**
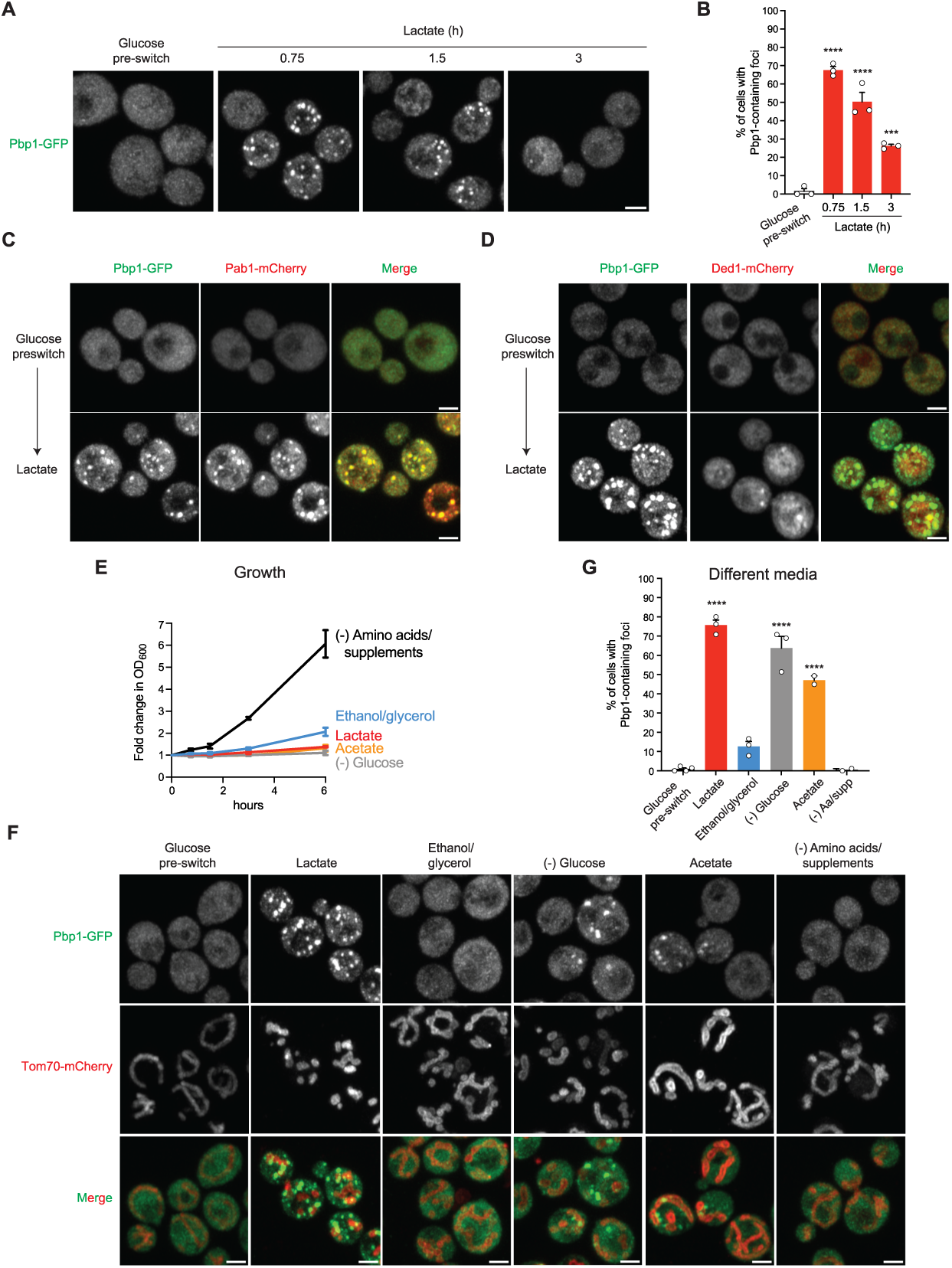
Pbp1 forms dynamic, transient condensates in response to metabolic shift from glucose to lactate. (A) Confocal fluorescence microscopy images of yeast expressing endogenously-tagged Pbp1-GFP. Cells grown in glucose-containing minimal media until mid-log phase were switched to lactate-containing minimal media for the indicated incubation times. Pbp1-GFP foci were present at 0.75h and disassembled at later timepoints. (B) Percentage of cells containing Pbp1-GFP foci from experiments as in (A). Data are mean ± SEM, *n=3* independent experiments. (C, D) Pbp1-GFP foci co-localized with stress granule marker Pab1 but not with Ded1. Images of yeast expressing Pbp1-GFP (C) and Pab1-mCherry or Ded1-mCherry (D). Cells were grown in glucose and switched to lactate for 0.75 h. (E) Growth of wild type yeast switched from glucose to the indicated media. Lactate, ethanol/glycerol, and acetate are non-fermentable carbon sources. (-) Glucose indicates the absence of any carbon source. (-) Amino acids/supplements still have glucose. Data are mean ± SEM, *n=3* independent experiments. (F) Not all non-fermentable carbon sources are sufficient to promote Pbp1-GFP foci formation. Images of yeast expressing Pbp1-GFP and outer mitochondrial membrane marker Tom70-mCherry. Cells grown in glucose were switched to the indicated media conditions for 0.75 h. (G) Percentage of cells containing Pbp1-GFP foci from experiments as in (F). Data are mean ± SEM, *n≥2* independent experiments.(B, G) *n≥*40 cells per replicate. \*\*\**p<0.001*, \*\*\*\**p<0.0001*, One-way ANOVA in comparison to glucose pre-switch. Images are presented as maximum intensity projections. Scale bar: 2 µM

In response to changing physiological conditions or external insults, various biomolecular condensates assemble in the cytosol (Rajendran and Castaneda, 2025; Youn et al., 2019). These include stress granules (SGs) and P-bodies (PBs)—RNA granules that participate in post-transcriptional and translational regulation—as well as protein inclusion bodies that harbor protein quality control (PQC) components. Following the glucose-to-lactate switch, we examined colocalization of Pbp1 with established SG, PB, and PQC compartment markers (Figures 3C-3D, S3C-S3F). We found that Pbp1-GFP foci colocalized with the SG marker Pab1-mCherry (Figure 3C). On the other hand, only a fraction of Pbp1-GFP foci colocalized with another SG marker Pub1-mCherry (Figure S3B; arrows indicate Pbp1-GFP foci without Pub1-mCherry). Additionally, very few Pbp1-GFP foci colocalized with another SG marker Ded1-mCherry (Figure 3D). Notably, Pub1-mCherry and more particularly Ded1-mCherry formed fewer foci compared with Pbp1-GFP and Pab1-mCherry, suggesting distinct functional roles for these SG proteins Pbp1 and Pab1 during the metabolic shift to lactate. In contrast to SGs, PBs, known to be enriched with factors involved in mRNA decapping and decay, can exist even in the absence of stress (Coller and Parker, 2005; Hubstenberger et al., 2017). This was evident from the presence of a few foci-forming Dhh1-mCherry, a PB marker, in glucose (Figure S3C). Dhh1-mCherry formed additional foci upon transfer to lactate, some of them colocalizing with Pbp1. We observed similar results with another PB marker, Dcp2-mCherry, showing partial colocalization of Pbp1-GFP with PBs upon switch to lactate (Figure S3D). Lastly, we assessed Pbp1 colocalization with PQC compartment markers Hsp104-mCherry and Hsc82-mCherry (Figures S3E-S3F). Hsp104 is a cytosolic disaggregase that associates with and resolves misfolded proteins or aggregates (Sanchez et al., 1992; Sontag et al., 2017), whereas Hsc82 is a chaperone of the Hsp90 family involved in protein refolding (Escusa-Toret et al., 2013; Sontag et al., 2017). Hsp104-mCherry or Hsc82-mCherry foci formed partial contact with Pbp1-GFP foci, but there was no clear spatial overlap. This suggests that Pbp1 and PQC condensates are spatially distinct populations, and that partial contact may facilitate the exchange of components.

Redox modulation of stress granule assembly has been described in multiple studies, although mechanisms are unclear (Chen and Liu, 2017). We investigated how Pbp1 distribution changes when known oxidative stressors are introduced to the media. Treatment with sodium arsenite for a duration and concentration reported to trigger stress granule formation in yeast did not cause Pbp1 to assemble into discrete foci-like structures (Figure S3G) (Cairo et al., 2024; Jacobson et al., 2012). However, Hsp104-mCherry punctae were observed, indicating that arsenite disrupts protein folding and promotes aggregation (Figure S3H). Similarly, exogenous addition of H_2_O_2_ at a typical oxidative stress-inducing concentration did not form Pbp1 granules (Figure S3G). Higher H_2_O_2_ levels led to mitochondrial fragmentation but did not generate distinct Pbp1 granules (Figure S3I). Instead, Pbp1-GFP fluorescence intensity decreased, and only at a supraphysiological concentration of 0.025% (∼7.3 mM) were small, non-discrete Pbp1-GFP puncta observed (Figure S3I).

In summary, Pbp1 forms transient condensates prominently during the glucose-to-lactate switch, but not under other oxidative stressors (i.e. arsenite, H_2_O_2_ treatment), and subsequently disassembles without re-addition of glucose. These results suggest that the cell’s metabolic state dictates Pbp1 dynamics that may facilitate respiratory adaptation.

### Transition to respiratory metabolism is insufficient to promote Pbp1 condensate assembly

Next, we confirmed enhanced respiratory capacity during the shift from glucose to lactate (Figure S3J). This was evidenced by the elevated mitochondrial biogenesis reflected in the gradual increase in the levels of mitochondrial proteins Por1 and Cox1-4. For broader context, we compared this shift to other established models that elicit respiratory metabolism: switching to other non-fermentable carbon sources (ethanol/glycerol, acetate) and complete glucose withdrawal [(-) glucose] (Kayikci and Nielsen, 2015; Turcotte et al., 2010). All of these glucose-depleted conditions also increased mitochondrial biogenesis (Figure S3F). However, the onset of mitochondrial protein accumulation varied depending on the specific starvation condition: the increase was fastest (at 1.5 h) in ethanol/glycerol, intermediate in acetate and lactate, and slowest in (-) glucose. This indicates inherent differences in substrate utilization and pathway activation. In contrast, amino acid and supplement starvation in the presence of glucose did not consistently induce mitochondrial protein abundance (Figure S3J). Additionally, we measured yeast growth rates across all conditions. As expected, cells maintained robust growth during amino acid and supplement starvation in the presence of glucose, when mitochondrial activity remained repressed (Figure 3E). Under various glucose starvation conditions, cell growth mirrored rates of mitochondrial protein accumulation: fastest in ethanol/glycerol, intermediate in acetate and lactate, and slowest in (-) glucose (Figure 3E).

Now that we have validated that different glucose starvation set-ups promote mitochondrial biogenesis (Figure S3J), we next determined whether Pbp1-GFP foci formation is a conserved response across these metabolic transitions. Pbp1-GFP foci formation was observed when switching to lactate, (-) glucose, or acetate but was significantly less during the shift to ethanol/glycerol (Figures 3F-3G). Specifically, at 0.75 h, 70-80% of cells in lactate showed Pbp1-GFP foci, compared with ∼65% in (-) glucose and ∼50% in acetate. Notably, yeast cells have more Pbp1-GFP foci per cell in lactate than in (-) glucose or acetate. In contrast, only ∼12% of yeast switched to ethanol/glycerol formed Pbp1-GFP foci (Figures 3F-3G), indicating that the absence of glucose does not always promote Pbp1 assembly. Moreover, maintaining glucose while starving cells of amino acids and supplements prevented Pbp1-GFP foci formation (Figures 3F-3G), suggesting that this foci formation is not a response to generalized cellular stress.

Although all tested glucose depletion states promoted mitochondrial biogenesis (Figure S3J), we observed distinct changes in mitochondrial morphology. These differences depended on the specific starvation condition, as visualized using the outer mitochondrial membrane protein marker Tom70 (Figure 3F). In the glucose pre-switch, mitochondria showed a typical elongated and tubular structure. However, mitochondria became highly networked and slightly swollen in ethanol/glycerol and acetate, whereas they were fragmented in lactate and (-) glucose (Figure 3F). These imaging data highlight that distinct glucose starvation conditions differentially modify mitochondrial structure, which may impact mitochondrial function and dynamics (Singh et al., 2025).

Collectively, not all non-fermentable carbon sources that facilitate the transition to respiratory metabolism are sufficient to promote Pbp1 condensate assembly. This leads us to hypothesize that a factor or metabolite produced upon switching to lactate, (-) glucose, or acetate stimulates Pbp1-GFP foci formation. Alternatively, a factor present in ethanol/glycerol may prevent Pbp1 condensate assembly or promote rapid disassembly.

### Interactome of lactate-induced Pbp1 condensates reveals proteins associated with translational regulation and mitochondrial function

Thus far, we have demonstrated that Pbp1 condensates are dynamic, transient structures we hypothesize to play a role in the cell’s adaptive response during the metabolic shift from glucose to lactate. Stress granule (SG) constituents are dictated by the type of cell and the kind of stress, including its magnitude and duration (Buchan et al., 2011; Demeshkina and Ferre-D’Amare, 2025; Protter and Parker, 2016). However, the identities of the components of Pbp1 assemblies induced by the glucose-to-lactate switch remain unknown. To this end, we carried out proteomics following SG enrichment and Nanotrap affinity purification of Pbp1-GFP (Kramer et al., 2023; Wheeler et al., 2017) (Figures 4A-4B and S4A). Pbp1 interactors after a 0.75 h-switch to lactate were compared with those in glucose pre-switch. Untagged Pbp1 in both media conditions was included as additional controls to filter out non-specific background binding (Figure 4A and S4A). Pbp1-GFP in the whole cell lysate (S_2k_) was detected in both growth conditions (Figure 4B). Importantly, Pbp1-GFP was more enriched in the SG fraction (S_850_) upon shift to lactate (Figure 4B). In contrast, the control soluble protein G6PD was more abundant in the whole lysate than in the SG fraction. On the other hand, Cox4, a control membrane protein, was enriched in the SG of the lactate-switched sample compared with the glucose pre-switch but did not co-immunoprecipitate with Pbp1.

**Fig 4.**
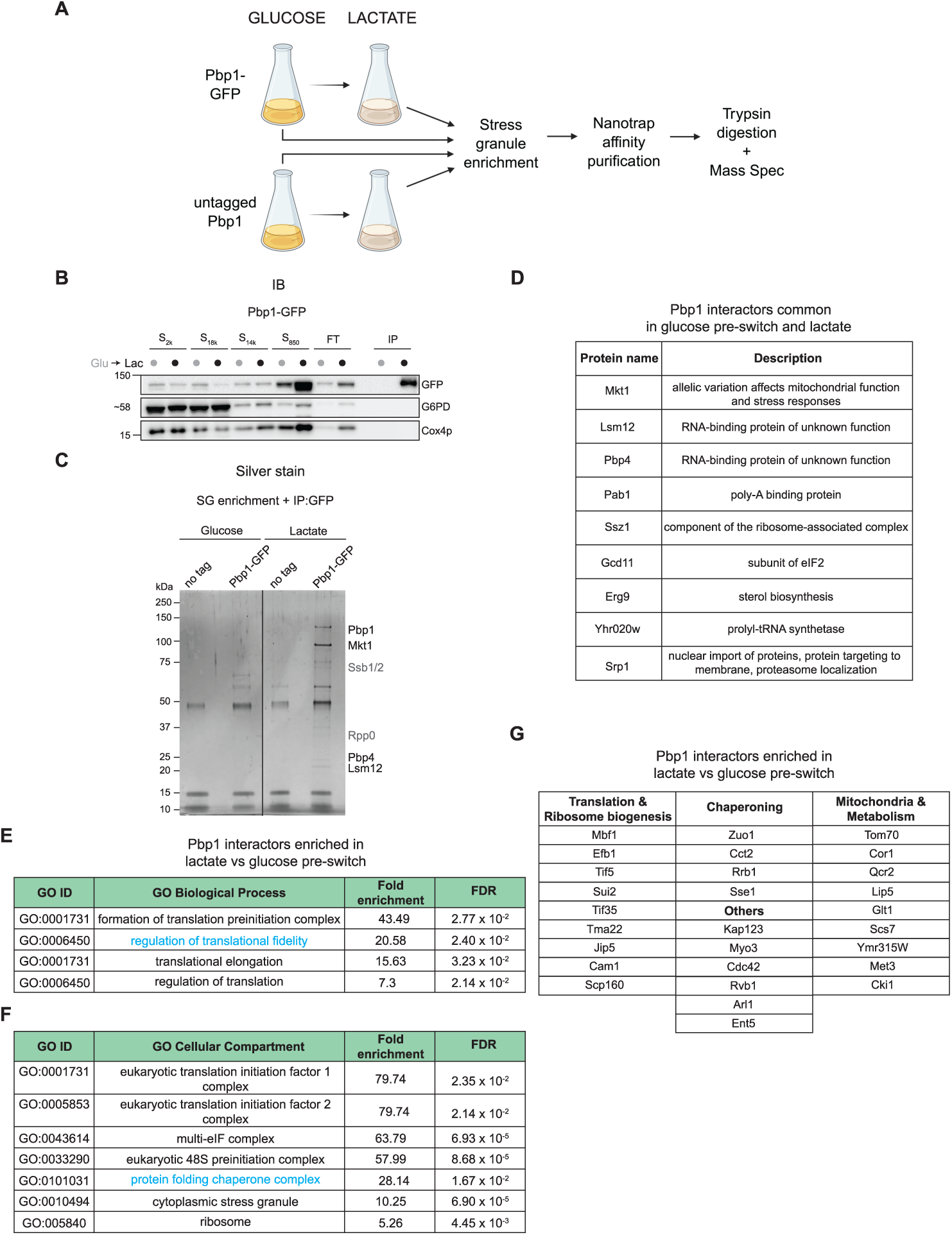
Proteomic landscape of lactate-induced Pbp1 condensates. (A) Cells expressing Pbp1-GFP or untagged Pbp1 were grown in glucose or switched to lactate for 0.75 h then subjected to mild lysis and granule enrichment. Granule-enriched fractions were used for nanotrap affinity purification. Co-purified proteins were analyzed by tandem mass spectrometry. (B) Immunoblot showing Pbp1-GFP purification from cells grown in glucose (Glu) or switched to lactate (Lac). S, supernatant; S_2k_, cell lysate; S_18k_, from 1^st^ enrichment spin; S_14k_, from 2^nd^ enrichment spin; S_850_, SG-enriched; FT, flow-through; IP, GFP immunoprecipitation from S_850_. G6PD and Cox4p served as soluble and membrane fraction controls, respectively. Both did not co-elute with Pbp1-GFP. (C) Silver stain of granule IP samples in (B). Pbp1-GFP was easily visible from the lactate sample. Strongly associated proteins verified by mass spectrometry are labeled. (D) Pbp1-GFP interactors detected in both glucose and lactate switch conditions. (E, F) Gene ontology (GO) analyses for biological processes (E) and cellular compartment (F) of Pbp1-GFP interactors enriched in lactate compared to glucose pre-switch. (G) List of Pbp1-GFP interactors enriched in lactate compared to glucose pre-switch.

Elution fractions were visualized with silver staining, showing effective pulldown of Pbp1-GFP from the SG fraction of cells shifted to lactate, as well as other proteins strongly associated with Pbp1 (Figure 4C). Proteomics of co-eluted proteins with Pbp1 in both glucose pre-switch and lactate conditions captured established Pbp1 binding partners, such as Mkt1, Lsm12, Pbp4, and Pab1 (Swisher and Parker, 2010; Tadauchi et al., 2004) (Figure 4D). Other consistent interactors we found include proteins involved in different aspects of translation, such as the ribosome-associated complex (RAC) component Ssz1, the translation initiation factor Gcd11, and the prolyl-tRNA synthetase Yhr020w. Squalene synthase Erg9 and nuclear import factor Srp1 were also consistently present in our Pbp1 pulldowns (Figure 4D).

Gene Ontology (GO)-Biological Processes (BP) terms relating to fructose 1,6-bisphosphate metabolism, ATP metabolism, ribose phosphate biosynthesis, and purine nucleotide biosynthesis were enriched in the catalog of Pbp1 interactors in glucose (Figure S4B). For cellular compartments, this list was populated by proteins found in the 6-phosphofructokinase complex (i.e., PFK1 and PFK2, rate-limiting enzymes of glycolysis), the nuclear protein import complex, the cytoplasmic stress granule, the mitochondrial outer membrane, and the ribosome (Figure S4C). This implicates Pbp1 in energy metabolism during glycolysis, consistent with our prior observation that it promotes clearance of glycolytic proteins following switch to lactate (Fig. 1F, 1H).

Focusing on Pbp1 interactors enriched in lactate relative to glucose, the list was overrepresented with proteins involved in translation initiation, elongation, and fidelity regulation (Figure 4E). We also found constituents of protein folding chaperone complexes aside from those present in translation initiation complexes, stress granules, and ribosomes (Figure 4F). Interestingly, we also detected that ribosome biogenesis- as well as mitochondria- and metabolism-related proteins were highly enriched in the lactate-switched SGs (Figure 4G). In the next section, we explored how Pbp1 regulates mitochondrial function and its potential role in cellular adaptation during the glucose-to-lactate metabolic shift.

### Lactate-induced Pbp1 granules are in close association with functional mitochondria

The identification of mitochondrial and metabolism-related proteins from our Pbp1 granule interactome data upon lactate switch (Figure 4G) provides a potential mechanistic basis for our previous finding that Pbp1 loss impairs mitochondrial function (van de Poll et al., 2023). However, how Pbp1 localizes to or affects mitochondria remains unclear as it lacks a canonical mitochondrial targeting signal (Figure S5A). Intriguingly, Pbp1 has been detected in several high-throughput studies aimed at defining a comprehensive, high-confidence mitochondrial proteome (Morgenstern et al., 2017; Reinders et al., 2006; Vogtle et al., 2017). Examination of these datasets revealed that Pbp1 is either assigned to the outer mitochondrial membrane (OMM) (Morgenstern et al., 2017) or remains unclassified into a submitochondrial fraction (Vogtle et al., 2017). The latter case may be explained by dual protein localization, transitioning between soluble and membrane-associated forms, or physical interactions with established OMM components. Thus, we were intrigued to detect the OMM protein Tom70 co-eluting with Pbp1 during the glucose-to-lactate switch when Pbp1 granules are abundant (Figure 4G).

To investigate a possible relationship between Tom70 and Pbp1 during this metabolic shift, we monitored cells co-expressing Tom70-mCherry and Pbp1-GFP. Live-cell imaging revealed extensive mitochondrial membrane remodeling, in addition to the assembly and disassembly of Pbp1-GFP foci (Figures 3A-3B, S5B). We quantified mitochondrial morphology dynamics: while cells in glucose mostly displayed tubular mitochondria, switching to lactate led to mitochondrial fragmentation and aggregation (Figure 5A). Upon continuous incubation in lactate, the percentage of cells with tubular mitochondria increased, and at the 6 h timepoint, the distribution of mitochondrial morphology returned to what was observed pre-switch. Time-lapse fluorescence imaging demonstrated that Pbp1-GFP foci formation precedes mitochondrial fission (Figure S5C). Foci started 5 min after the switch to lactate and further increased in size, whereas mitochondrial fission started at ∼10 min and became more obvious at 15 and 20 min after lactate switch. Similarly, Pbp1-GFP foci disassembly preceded mitochondrial fusion, with condensates mostly resolved at 3h (Figure S5B) when ∼70% cells still have fragmented/aggregated/intermediate mitochondrial morphologies (Figure 5A).

**Fig 5.**
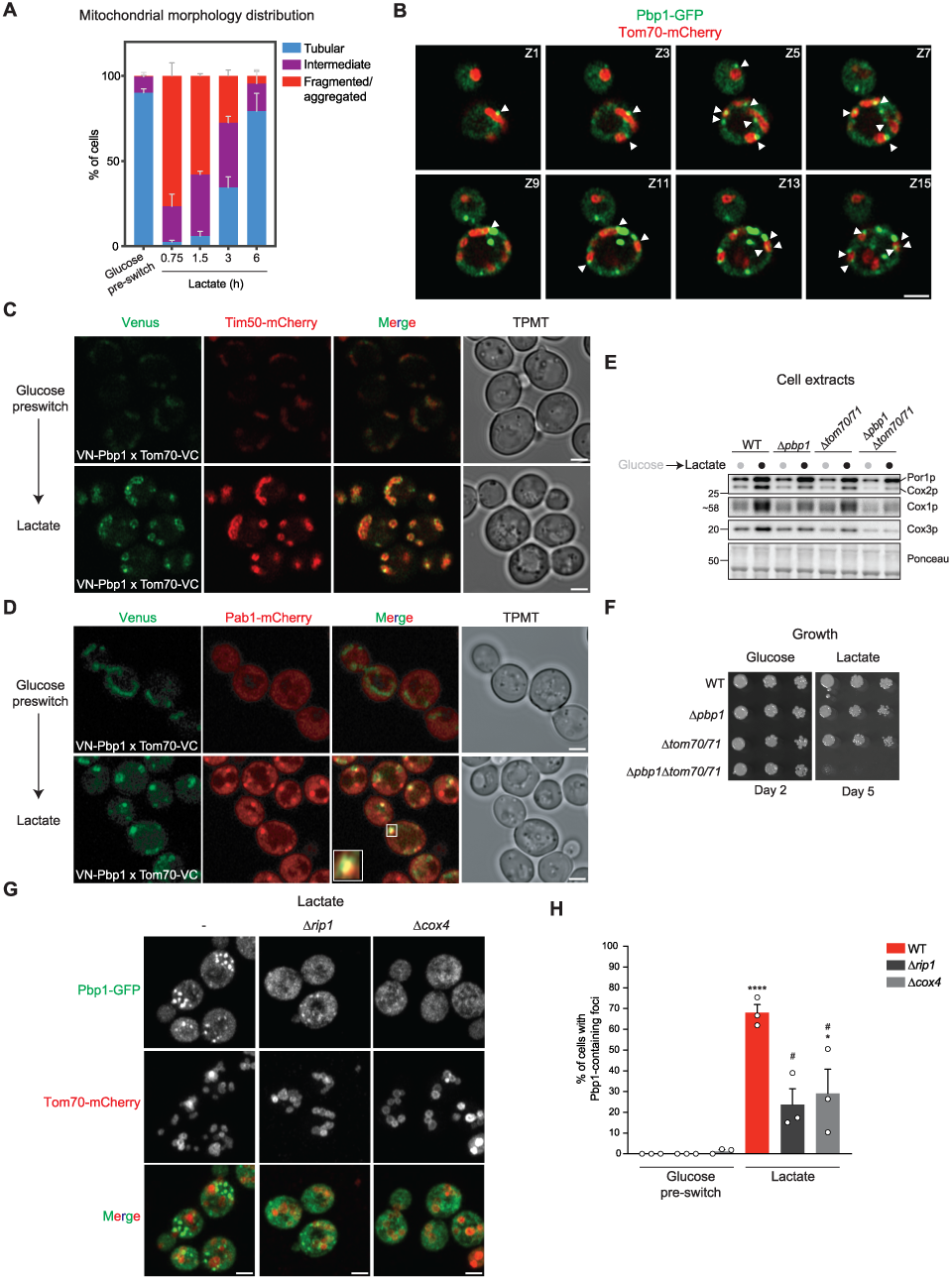
The metabolic shift from glucose-to-lactate triggers Pbp1 assembly into mitochondria-associated granules. (A) Quantification of mitochondrial morphology distribution marked by Tom70-mCherry during different durations of glucose-to-lactate switch. Data are mean ± SEM, *n≥3* independent experiments. (B) Super-resolution z-stack images of cells expressing Pbp1-GFP and Tom70-mCherry and shifted from glucose to lactate for 0.75 h. White arrows mark Pbp1-GFP granule-mitochondrial fragment overlap or proximity. (C) Bimolecular fluorescence complementation (BiFC) assay of cells co-expressing Pbp1 tagged at the N-terminal with the Venus N-terminal fragment (VN-Pbp1) and Tom70 tagged at the C-terminal with the Venus C-terminal fragment (Tom70-VC). Cells were grown in glucose-containing media or switched to lactate-containing media for 0.75 h. Tim50 is an inner membrane mitochondrial marker. (D) BiFC assay of cells co-expressing VN-Pbp1 and Tom70-VC, with Pab1-mCherry marking stress granules. Cells were grown in glucose-containing media or switched to lactate-containing media for 0.75 h. (*inset*) In lactate, the yellow signal denotes the granule-mitochondrion interface *(inset)*. (E) Immunoblotting for select mitochondrial proteins in cell extracts from the indicated strains grown in glucose or switched to lactate for 6h. Por1p is an outer mitochondrial membrane protein. Cox1p-Cox3p are mtDNA-encoded proteins. Ponceau stain served as a loading control. (F) Serial dilutions of the indicated yeast strains. Cells were grown on glucose-containing minimal media, spotted onto glucose- or lactate-containing minimal media plates, and incubated at 30°C for the indicated durations. (G) Pbp1 granule assembly requires functional mitochondria. Shown are images of yeast expressing Pbp1-GFP and Tom70-mCherry in WT, *Δrip1*, or *Δcox4* background grown in glucose- or shifted to lactate-containing media for 0.75 h. (H) Percentage of cells containing Pbp1-GFP foci from experiments as in (G). Data are mean ± SEM, *n=3* independent experiments. (A, H) *n≥*40 cells per replicate. (G) Images are presented as maximum intensity projections. (B-D, G) Scale bar: 2 µM (H) \**p<0.05,* \*\*\*\**p<0.0001*, One-way ANOVA in comparison to WT, glucose pre-switch. ^#^*p<0.05,* One-way ANOVA in comparison to WT, lactate, 0.75h.

Maximum intensity projection (MIP) images of Pbp1-GFP and Tom70-mCherry indicated that Pbp1 condensates overlapped with or were juxtaposed to mitochondrial fragments (Figure S5B). These Pbp1-GFP foci proximal to mitochondria also contained Pab1-mCherry (Figure S5D). Airyscan super-resolution images were taken along the z-axis to better capture the physical overlay between Pbp1 and Tom70 (Figure 5B). To characterize this interaction further, we used the split Venus bimolecular fluorescence complementation (BiFC) assay, an established method for visualizing membrane contact sites (Alford et al., 2012; Shai et al., 2018; Sung and Huh, 2007) (Figures 5C-5D). We fused half of a Venus fluorescent protein to the N-terminus of Pbp1 (VN-Pbp1) and the other half to the C-terminus of Tom70 (Tom70-VC) (Figure 5C). Under preswitch conditions, a low Venus signal outlined the mitochondria, suggesting a small basal pool of Pbp1 near Tom70. Following the shift to lactate, the Venus signal intensified, reflecting increased points of physical contact between Pbp1 and Tom70. The Venus signal was found surrounding the inner mitochondrial membrane marker Tim50, forming puncta at some interface. Importantly, negative controls expressing only VN-Pbp1 or Tom70-VC showed no detectable Venus signal in either media condition (Figure S5E). Notably, appending a Venus fragment to the C-terminus of Pbp1 (Pbp1-VN) and expressing this with Tom70-VC did not result in a functional fluorescent signal (Figure S5F). This is consistent with the C-terminal location of the Pbp1 low complexity domain (LCD), which mediates self-assembly and is sequestered within the granule, restricting cytosolic access. Next, we examined the colocalization of the BiFC Venus signal with Pab1-mCherry (Figure 5D). Overlapping Venus and Pab1 signals showed distinct yellow foci, highlighting the SG region in close proximity with mitochondria (inset). Quantification revealed that ∼60% of Pab1-containing foci are in close physical association with mitochondria.

Interestingly, absence of Rip1p, a respiratory complex (RC) III subunit, or of Cox4p, a RC IV subunit, reduces the percentage of cells that can form Pbp1-GFP foci (Figures 5H-I). This suggests that having functional mitochondria is a requirement for efficient Pbp1 granule formation.

### Pbp1 and the TOM complex act cooperatively to sustain mitochondrial function and respiratory growth

Pbp1 granules can associate with the mitochondrion during the switch to lactate as shown by Pbp1-Tom70 interactions (Figures 5B-5C and S5B). We asked if Pbp1 acts at this granule-mitochondrion interface by having a functional relationship with the OMM.

Tom70 and its lowly expressed paralog Tom71 are non-essential subunits of the translocase of the outer membrane (TOM), functioning as mitochondrial-targeting receptors and cytosolic (co)chaperone recruiters (Backes et al., 2021; Opalinski et al., 2018; Young et al., 2003). We generated a strain lacking both Pbp1 and Tom70/Tom71 (*Δpbp1Δtom70/71*) and compared it with *Δpbp1* or *Δtom70/*t*om71*. We found that under lactate conditions, *Δpbp1Δtom70/71* showed reduced levels of mtDNA-encoded Cox1, Cox2, and Cox3 compared with wild type, *Δpbp1*, or *Δtom70/71* (Figure 5E). Consistent with this finding, the *Δpbp1Δtom70/71* showed a severe synthetic growth defect as opposed to the growth of wild type, *Δpbp1*, or *Δtom70/71* (Figure 5F). This extreme growth deficiency was only observed in lactate as *Δpbp1Δtom70/71* showed normal growth in glucose (Figure 5G). Altogether, these genetic data suggest that the Pbp1 condensate-mitochondria interface is functionally linked to the TOM machinery, working cooperatively to promote mitochondrial biogenesis and respiratory growth during the metabolic transition from glucose to lactate.

### Dynamic temporal regulation of Pbp1 condensates mitigates mitochondrial import defects and coordinates post-stress translation

The C-terminal low complexity domain (LCD) of Pbp1 mediates self-association and enables phase separation *in vitro* and during methionine-depleted respiratory growth (Kato et al., 2019; Yang et al., 2019). *In vivo*, this translates into a non-uniform distribution of Pbp1 and the ability of these Pbp1 assemblies to be pelletable, in contrast to the distinct foci-like granules characteristic of other biomolecular condensates (Yang et al., 2019). This LCD contains an atypically high number of methionine residues. In our earlier work, truncation of the LCD or replacement of 8 methionines within the LCD with serine weakened Pbp1 assemblies, whereas substitution with phenylalanine or tyrosine resulted in more stable assemblies (Kato et al., 2019; Yang et al., 2019). We then asked whether the Pbp1 LCD plays a conserved role in promoting condensate formation during the metabolic shift from glucose to lactate, during which we observe Pbp1 colocalizing with the stress granule marker Pab1 in defined punctae. In this study, we utilized the following mutants: LCD truncation (ΔLCD), and all 24 non-initiator methionines of Pbp1, most of which are at the LCD, substituted with serine (M24S), phenylalanine (M24F), or tyrosine (M24Y). Under glucose pre-switch, we did not observe distinct Pbp1-GFP foci in any mutant strain (Figures 6A-6B). In contrast, at 0.75 h post-lactate shift, the ΔLCD mutant and M24S strains showed fewer Pbp1-GFP foci, while M24F and M24Y showed more in comparison to WT. At 3 h in lactate, ∼10% cells in M24S and ΔLCD strains showed Pbp1-GFP condensates while ∼50% of cells in the M24F and M24Y mutants still retained Pbp1-GFP foci (Figures 6A-6B). Thus, M24S and ΔLCD mutants failed to assemble as many Pbp1 granules, whereas M24F and M24Y mutants gave rise to more persistent Pbp1 granules. This is consistent with the strength of *in vitro* self-assembly documented for each Pbp1 variant. As such, these results suggest that during the glucose-to-lactate transition, the methionines at the LCD are critical for the timing of assembly and disassembly of Pbp1 condensates.

**Fig 6.**
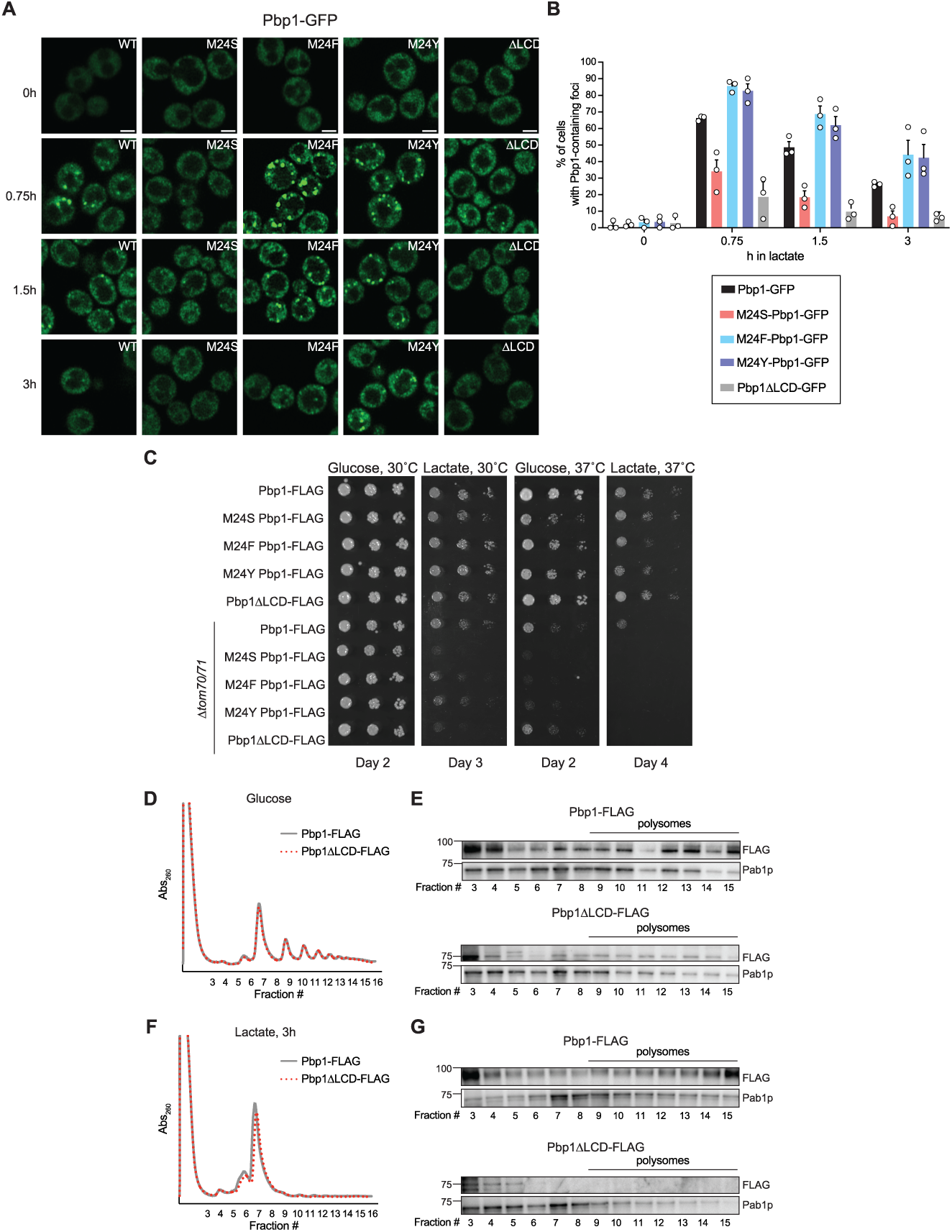
Dynamic Pbp1 granule assembly and disassembly is important during mitochondrial import stress. (A) Cells expressing GFP-tagged Pbp1 WT or mutants (M24S, methionine to serine; M24F, methionine to phenylalanine; M24Y, methionine to tyrosine; ΔLCD, low complexity domain truncation) were grown in glucose- or shifted to lactate-containing media for 0.75 h then imaged for the indicated durations. Across all time-points, less cells form Pbp1-GFP foci when expressing the M24S or ΔLCD variant compared to WT Pbp1. At later timepoints, Pbp1-GFP foci persisted longer in the M24F and M24Y mutants. (B) Percentage of cells containing Pbp1-GFP foci from experiments as in (A). Data are mean ± SEM of at least three independent experiments. (C) Serial dilutions of the indicated yeast strains. Cells were grown on glucose-containing minimal media, spotted onto glucose- or lactate-containing minimal media plates, and incubated at 30°C for the indicated durations. (D) Polysome profile of cells expressing Pbp1-FLAG or Pbp1ΔLCD-FLAG grown in glucose until log phase. (E) Immunoblot for Ppbp1-FLAG or Pbp1ΔLDF-FLAG using fractions collected in (D). Both Pbp1-FLAG and Pbp1ΔLCD-FLAG can be detected in polysome fractions. Pab1 is present in all fractions. (F) Polysome profile of cells expressing Pbp1-FLAG or Pbp1ΔLCD-FLAG grown in glucose and switched to lactate for 3h. (G) Immunoblot for Ppbp1-FLAG or Pbp1ΔLDF-FLAG using fractions collected in (F). Pbp1-FLAG can be detected in polysome fractions but not Pbp1ΔLCD-FLAG. Pab1 is present in all fractions.

Interestingly, a lower capacity for Pbp1 foci formation did not prevent the assembly of stress granules, as marked by Pab1-mCherry (Figure S6A). Hence, the Pbp1 LCD is important for Pbp1 recruitment into SGs upon lactate switch but is not absolutely required for general SG assembly. With this information, we can separate the consequences of not having Pbp1 in the granule from the cell’s inability to assemble SGs.

We next asked about the relationship between the temporal regulation of Pbp1 assembly/disassembly and the TOM machinery. Specifically, we determined the impact of the Pbp1 mutants in the absence of Tom70/71 (Figures 6C and S6B-S6F). In glucose, all mutants grew regardless of the presence or absence of Tom70/71 (Figure 6C). In lactate, however, all Pbp1 mutants displayed reduced growth in *Δtom70/71*. At elevated temperature (37°C), even in glucose, the growth of the M24 mutants was impaired in the *Δtom70/71* background. On the other hand, growth in lactate at 37°C prevented the growth of all mutants, with the WT Pbp1-FLAG strain still showing some growth. Overall, our data suggest that dysregulated Pbp1 assembly and disassembly – whether less in M24S or ΔLCD or more persistent in M24F or M24Y – are functionally incompatible with a defective TOM machinery. This highlights the need for a dynamic temporal regulation of Pbp1 granule formation and dissolution during mitochondrial import stress caused by a compromised TOM machinery.

This temporal regulation implies that the subsequent disassembly of Pbp1 condensates is just as important as their formation. Once the stress driven by the switch to lactate subsides, the dissolution of Pbp1-containing granules occurs. We hypothesize that when Pbp1 predominantly returns to the soluble form, it will then interact with polysomes to carry out its role in translation. To explore this, we interrogated how this process is affected in Pbp1ΔLCD, a mutant that forms fewer granules (Figures 6A-6B). Analysis of polysome profiles in glucose showed that full-length Pbp1 co-sedimented with polysomes, as did Pbp1ΔLCD (Figures 6D-6E). However, 3h after the switch to lactate, when most of the Pbp1 condensates had dissolved, Pbp1 was present in the polysome fractions, while Pbp1ΔLCD was not (Figures 6F-6G). Longer incubation in lactate did not restore the association of Pbp1ΔLCD with polysomes (Figures S6E-S6F). These results indicate that the LCD of Pbp1 is vital for its presence in polysomes during growth in lactate. Overall, this data emphasizes the importance of Pbp1’s LCD in facilitating its role during metabolic stress. We propose that recruitment of Pbp1 to stress granules in response to the lactate switch enables Pbp1 to later interact with polysomes, promoting the translation of a subset of proteins near the mitochondrion and potentiating recovery from stress.

## DISCUSSION

Physiological and environmental conditions that trigger higher energy demands activate cellular strategies for mitochondrial respiratory adaptation (Bennett et al., 2022). These mechanisms that preserve cell fitness and survival require the intimate crosstalk between various cellular compartments. In this study, we demonstrate that the stress granule protein Pbp1 plays multiple, dynamic roles to ensure optimal oxidative metabolism during respiratory growth.

Under nutrient-limiting conditions in the presence of the non-fermentable carbon source lactate, yeast cells undergo bulk autophagy, even when nitrogen is present (Wu and Tu, 2011). Pbp1 is required during such adaptations, since in its absence, autophagy is repressed (Yang et al., 2019). However, using a dynamic SILAC approach to investigate how Pbp1 absence influences proteome-wide clearance rates, we show that Pbp1 loss in a nutrient-deplete, respiratory setup sensitizes specific protein categories to clearance—mitochondrial and peroxisomal proteins involved in oxidative metabolism (Figure 1E). On the other hand, there was a delayed clearance of proteins involved in glycolysis (Figure 1F). Previously, we reported that Pbp1 is necessary for the efficient translation of a select subset of mitochondrial mRNAs, including those that encode for mitoribosomal proteins (van de Poll et al., 2023). Because respiratory Complex IV (CIV) harbors three mtDNA-encoded subunits that rely on the mitoribosome for translation, the absence of Pbp1 may lead to unassembled subunits or stoichiometrically imbalanced CIV that can be prone to degradation by mitochondrial proteases (Deshwal et al., 2020). In support of this scenario is our protein clearance data, which demonstrates that Complex IV assembly factors were cleared faster. Moreover, the faster clearance of peroxisomal proteins suggests that once mitochondrial respiratory function is compromised, accelerated degradation of peroxisomal proteins may follow. As fatty acid intermediates that normally flow from peroxisomal to mitochondrial β-oxidation may back up, a compromised mitochondrial respiration may render peroxisomes metabolically futile (Fransen et al., 2017; Schrader et al., 2015).

During the transition from glucose to lactate media, we found that Pbp1 assembles into discrete, dynamic foci (Figure 3A). These Pbp1-containing granules resemble canonical stress-driven condensates (Figure 3C) and may serve as a spatially restricted platform for protecting select RNAs or proteins in response to acute stress and during eventual respiratory adaptation. These lactate-induced Pbp1 granules form puncta that are distinct from Pbp1 assemblies during logarithmic growth in lactate (Figure S3A), which appear heterogeneous (Yang et al., 2019). These results reveal the differences in Pbp1 cellular distribution, and likely composition and physical properties, between a sudden shift from glucose to lactate and an immediate, prolonged exposure to lactate.

Contrary to the current view that glucose deprivation results in the formation of Pbp1 granules (Grousl et al., 2022), our data examining the shift from glucose to various respiratory substrates suggest that this is not always the case. Glucose to lactate transition triggers prominent Pbp1 granule assembly, whereas shifting to ethanol/glycerol does not (Figures 3F-3G). This data indicates that differential metabolic assimilation of carbon sources is an important aspect of condensate dynamics. Various carbon substrates (i.e., lactate, ethanol, and glycerol) follow distinct entry routes and subsequent pathways for their metabolism. We speculate that the utilization of either lactate or ethanol/glycerol will impact metabolic pathways differently, and the extent of metabolite abundance alterations and the rate at which these changes occur, particularly those associated with mitochondrial activation, may contribute to Pbp1 condensate dynamics.

We did not observe assembly of Pbp1 granules upon treatment with known oxidative stressors (Figure S3G and S3I). The induction of SG formation by arsenite is robust in mammalian cell models, exerting effects in the sub-millimolar range, and has been mostly characterized in this setting (Anderson and Kedersha, 2008; Campos-Melo et al., 2021; Gilks et al., 2004). In yeast, however, multiple studies of arsenite-driven SG dynamics have used the fission yeast *Schizosaccharomyces pombe* (Nilsson and Sunnerhagen, 2011; Satoh et al., 2012; Tomimoto et al., 2024). In contrast, SG studies in the budding yeast Saccharomyces cerevisiae have largely focused on glucose starvation, heat shock, and sodium azide treatments (Buchan et al., 2011; Grousl et al., 2022; Swisher and Parker, 2010). For our experiments, we utilized CEN.PK, a prototrophic budding yeast strain, while the limited accounts dealing with arsenite were performed in S288C/S288C-derived strains (Cairo et al., 2024; Turakhiya et al., 2018). S288C is documented to have an unstable mitochondrial genome (Dimitrov et al., 2009), as well as a polymorphism in Mkt1, a bona fide Pbp1 interactor, that could compromise mitochondrial phenotypes (Caballero et al., 2025) and confound imaging-based granule-related studies. In addition to tracking SG proteins at their endogenous, not overexpressed, levels and imaging carefully with minimal delays, this strain difference may also explain our inability to observe oxidative stressor-triggered SG formation in our system.

Upon switching from glucose- to lactate-containing media, we observed the formation of different types of condensates (Figures 3C-3D, S3B-S3F). Pbp1 granules exhibited various degrees of colocalization with different stress granule (SG) markers (Figures 3C-3D and S3B), with the most overlap with Pab1, suggesting the significance of Pbp1-Pab1 granule assembly during the transition to respiratory growth, and consistent with the bona fide interaction between Pbp1 and Pab1 (Mangus et al., 1998; Mangus et al., 2004). Moreover, we observed that Pbp1 granules were spatially close and interacted with protein quality compartments (PQC) markers (Figures S3E-S3F). The mechanisms driving physical associations among various condensates are not well established, although transient interactions may facilitate the transfer of RNAs and/or proteins between heterogeneous granules and may modulate gene expression. In the case of SG-PQC connectivity, it might also be an important aspect of chaperone-mediated SG monitoring, aimed at promoting timely clearance of SGs, ensuring proper SG dynamics, and preventing the persistence of aberrant SGs (Alberti and Carra, 2018).

We biochemically purified the cores of lactate shift-induced Pbp1 granules (Jain et al., 2016) and profiled constituents of its proteome (Figure 4). Aside from proteins involved in translation initiation and elongation, we identified regulators of translation fidelity, in particular the ribosome-associated complex (RAC) components Zuo1 and Ssz1 (Figures 4D, 4E and 4G). Upon glucose deprivation, global translation is dampened (Guzikowski et al., 2022). The identification of Zuo1 and Ssz1 in the Pbp1 granule-enriched fraction during this metabolic transition suggests that a pool of RAC components can be sequestered into the granule to enable rapid deployment and the resumption of translation once the most challenging part of the switch has passed. Acting as an obligate heterodimer, they stimulate the ATPase activity of the ribosome-bound chaperone Ssb1/2, which associates with nascent polypeptide chains to support *de novo* protein folding (Zhang et al., 2017). Reliance on Pbp1 granule assembly and RAC functionality may be more important for the translation of problematic mRNAs (i.e., prone to ribosome stalling). Properties that contribute to this difficult translation include runs of the same amino acid, structured mRNAs, highly positively charged stretches, and abundance of non-optimal codons in the corresponding transcripts (Yip and Shao, 2021), the last two properties having been observed for mitoribosomal subunits (Presnyak et al., 2015).

We establish that the biogenesis of Pbp1 granules arising from the glucose-to-lactate transition occurs on or near mitochondria (Figures 5B-5D, S5B-S5D). The reason for this is unclear, but it is plausible that a signal emanating from the mitochondrion and/or mitochondria-localized factors are involved. This topologically organized assembly of Pbp1 granules is reminiscent of heat shock-induced cytosolic protein aggregates forming on and associating with the mitochondrial surface (Liu et al., 2023; Zhou et al., 2014), although mechanisms of biogenesis are likely stress-specific.

Additionally, using a bimolecular fluorescence complementation assay, we determined close apposition between Pbp1 and the outer mitochondrial membrane Tom70, especially during the switch to lactate, consistent with Pbp1’s role in respiratory metabolism (Figures 5C-5D). Effective coordination of cellular responses necessitates organelle interactions and communication. For membrane-bound organelles, an important means of accomplishing this is through membrane contact sites, areas where different organelles are adjacent at the nanometer scale, held by molecular tethers. Such sites create platforms that facilitate signaling, organelle biogenesis, morphology maintenance, and the transport of lipids and metabolites, among others (Voeltz et al., 2024). In this study, we emphasize the functionality of the interaction between stress granules and mitochondria, contributing to the emerging field of associations between membrane-bound and membraneless organelles in both yeast and mammalian cells (Amen and Kaganovich, 2021; Lee et al., 2020; Ma and Mayr, 2018; Zhou, 2022).

While many of previous studies focused on stress-triggered protein aggregates, fewer have examined dynamic condensates induced by metabolic shifts. For this latter type, the physical nature and molecular identities of these interfaces, together with their functional relevance, warrant systematic and comprehensive investigation. What might be an advantage of the mitochondrial-association of Pbp1 granules upon switch to lactate? Since Pbp1 can bind mitochondrial mRNAs (van de Poll et al., 2023), one possibility is to protect them from the stress triggered by the glucose-to-lactate transition and to facilitate targeting and localized translation of difficult-to-translate mitochondrial mRNAs near the outer membrane import machinery once the stress subsides. Curiously, Cox1-3 of CIV are each integral membrane proteins with multiple transmembrane segments (Hartley et al., 2019; Marechal et al., 2012), which may necessitate special organization between membranes and the translational machinery. Determining the identities of the mRNAs in the Pbp1 granule is a significant next step.

We demonstrate that Pbp1 granule assembly in lactate depends on at least two requirements. The first is a functional mitochondrion. Respiratory complex mutants unable to respire show reduced Pbp1 granule formation, highlighting the necessity of active mitochondria in this process (Figures 5G-5H). Stressors such as sodium arsenite and H_2_O_2_ at concentrations expected to damage mitochondria also failed to induce Pbp1 granule assembly (Figures S3G and S3I), suggesting that mitochondrial-derived outputs, like ATP or the mitochondrial proton motive force, may support Pbp1 condensate formation. The connection of Pbp1 to mitochondrial function is further underscored by the severe synthetic growth defect observed in *Δpbp1Δtom70/71* grown in lactate (Figure 5F), consistent with Pbp1 and Tom70/71 import receptor functioning in complementary arms of respiratory complex biogenesis. Lactate metabolism may also decrease the NAD^+^/NADH ratio and alter metabolism in a manner that promotes condensate assembly. Of note, lactate has been shown to be a physiologically relevant carbon source in mammals and notably, in neurons and other brain cell types (Faubert et al., 2017; Hui et al., 2017).

The second requirement is the low-complexity domain (LCD) of Pbp1. We found that LCD truncation prevents Pbp1 partitioning into lactate-induced foci without affecting general granule assembly itself, indicating Pbp1 is a client protein that relies on its phase-separation capacity for granule recruitment rather than a scaffold required for nucleation of this type of condensate. Because LCD removal specifically affects Pbp1 localization to puncta without altering Pbp1 protein level or granule formation, phenotypes observed in this mutant can be attributed to loss of Pbp1 function within the granule and not general disruption of the granule compartment. This separation-of-function mutant thus provides a tool to distinguish Pbp1’s granule-specific activities from its cytosolic functions during the switch to lactate, a mechanistic dissection that has remained challenging for most stress granule components.

### A condensate required for respiratory metabolism?

Intriguingly, our data reveal phenotypes for Δ*pbp1* mutants specifically in the presence of a respiratory carbon source. Loss of Pbp1 results in a growth defect in lactate but not glucose, the slower clearance of a suite of proteins involved in glycolytic metabolism, as well as the reduced accumulation of key proteins involved in oxidative metabolism, especially CIV. These observations are consistent with the possibility that Pbp1-containing condensates are conducive towards respiration. Their proximity to the OMM could function to promote local translation of transcripts whose encoded proteins are destined for the mitochondria. Many of these are targets of the PUF protein Puf3 (Lee and Tu, 2015; van de Poll et al., 2023), which include every subunit of the mitoribosome. Perhaps some aspects of mitoribosome biogenesis occur co-translationally and are assisted by Pbp1 condensates. Subsequently, functional mitoribosomes are required for translation of mt-DNA encoded subunits of CIV, such as Cox1, Cox2, and Cox3. Lastly, we speculate that Pbp1-containing condensates may promote shuttling of cytosolic NADH into the mitochondria or facilitate the proton gradient for optimal oxidative metabolism.

Accumulating evidence indicates that compromised dynamics of membraneless organelles play a central role in age-related degenerative diseases, although the underlying molecular bases have been elusive (Aulas and Vande Velde, 2015; Mackenzie et al., 2017; Ryan and Rubinsztein, 2024). Using Pbp1 mutants that either fail to partition into lactate-induced granules or to disassemble in a timely manner, we show that dysregulated Pbp1 granule dynamics are deleterious in the setting of an impaired mitochondrial import machinery during respiratory growth (Figures 6A-6C). This reinforces the notion that condensates can be protective or aberrant depending on cellular context. We propose that Pbp1 granule persistence may delay the proper localized translation of mitoribosomal subunits and complex IV subunits/assembly factors, which rely heavily on Pbp1, and may become more detrimental when coordinated mitochondrial import cannot be achieved.

In summary, our study positions Pbp1 as a multifunctional regulator at the intersection of translational control, mitochondrial function, and stress response during metabolic adaptation. Further investigations aimed at defining the metabolic and organellar signals that license condensate biogenesis and clearance will be essential for understanding how membraneless organelles are integrated into the broader network of intracellular communication that governs cell fitness.

## METHOD DETAILS

### Yeast strain construction

Yeast strains used in this study were derived from the prototrophic CEN.PK (van Dijken et al., 2000) and are listed in Table S3. To generate gene deletion and tagged strains, PCR-amplified resistance cassettes with appropriate flanking sequences were used to replace the target gene or append the tag by homologous recombination, respectively (Longtine et al., 1998). Pbp1 mutants with domain deletion or mutations were constructed by PCR prior to integration into the endogenous locus in *Δpbp1*. Gene deletions or tagging were confirmed by immunoblotting and/or colony PCR.

### Growth conditions and media switches

Yeast media used include synthetic complete medium (0.67% yeast nitrogen base with ammonium sulfate and without amino acids, 0.79 g/L complete supplement mixture (CSM)) with glucose (SCD; 2% glucose), lactate (SCL; 2% D/L-lactate), ethanol/glycerol (2% ethanol, 3% glycerol), acetate (55 mM sodium acetate, 0.03% acetic acid), or no carbon source included ((-)glucose). Other experiments used synthetic medium (0.67% yeast nitrogen base with ammonium sulfate and without amino acids) with glucose (SD or (-) amino acids/supplements; 2% glucose) or lactate (SL; 2% lactate). Treatments with arsenite (SCD + 1 mM sodium arsenite) or hydrogen peroxide (SCD + 0.0025/0.005/0.01/0.025% (v/v) H_2_O_2_) were also performed.

For media switches, overnight pre-cultures of yeast strains grown in the specified media were inoculated into fresh media to an OD_600_ of 0.1-0.2 and were grown for several generations to mid-log or log phase with shaking at 30°C. Once OD_600_ reached ∼0.6-1, cells were quickly spun down, washed, and resuspended in new media, maintaining a similar OD_600_ range. Samples were collected and processed at indicated times. Centrifugations were carried out at 4,000*xg* for 2 min at room temperature.

### Dynamic SILAC (dSILAC) for protein clearance measurements

#### Culture preparation

WT or *Δpbp1* auxotrophic for lysine and arginine (*Δlys1/Δarg4*) were grown in SCD or SCL supplied with 50 µM ^13^C_6_ arginine and 50 µM ^13^C_6_ lysine (“labeled”) for several generations (∼40 h in log phase) to ensure incorporation of isotopic amino acids. SCD and SCL samples were collected before washing and dilution to OD_600_ of 0.5 in SD or SL with 50 µM arginine and 50 µM lysine (“unlabeled”). SD and SL samples were grown and collected at the following timepoints after media switch: 20, 40, 80, 160, 320, 640, 1280, 1920 and 2560 min.

#### Mass spectrometry and sample preparation

Cell pellets (approximately 2 × 10^8^ cells, equivalent to 10 OD_600_ units) were resuspended in lysis buffer (5% SDS in 50 mM triethylammonium bicarbonate [TEAB]; 20 µL per OD_600_ unit) and lysed with 100–150 µL of 0.5 mm glass beads by four 90 s rounds of vortexing, with 2 min rests between rounds to prevent overheating. The lysate was separated from the beads by piercing the bottom of the tube and centrifuging briefly at 1,000*xg* into a collection tube, then clarified by centrifugation at 16,000*×g* for 5 min. Protein concentration in the supernatant was determined by the bicinchoninic acid (BCA) assay, and 25 µg of protein from each sample was diluted to 25 µL (1 mg/mL) in lysis buffer and digested using S-Trap micro columns (ProtiFi). Proteins were reduced with 2 mM dithiothreitol (DTT) at 55°C for 60 min and alkylated with 10 mM iodoacetamide (IAA) at room temperature in the dark for 30 min. Samples were acidified with phosphoric acid to a final concentration of 1.2%, mixed with six volumes of 90% methanol in 100 mM TEAB, and loaded onto the S-Trap columns by centrifugation. Unless otherwise noted, all centrifugation steps were performed at 4,000*×g* for 1 min. The trapped proteins were washed twice with 150 µL of 90% methanol in 100 mM TEAB, rotating the column 180° between washes, with the second spin extended to 1.5 min to ensure that the column was dry. Proteins were then digested overnight at 37°C with 1 µg of trypsin (1:25 enzyme-to-protein ratio, w/w) in 20 µL of 50 mM TEAB. Peptides were eluted sequentially with 20 µL of 0.1% trifluoroacetic acid (TFA) in water and 40 µL of 50% acetonitrile containing 0.1% TFA. The combined eluates were dried by vacuum centrifugation without further desalting and resuspended in 25 µL (approximately 1 µg/µL), and 3 µL (approximately 3 µg) of each sample was analyzed by LC-MS/MS.

#### Mass spectrometry analysis

Peptides were loaded onto a 100 µm × 30 cm C18 nano-column packed with 1.8 µm beads (Sepax) using an Easy nLC-1200 HPLC system (Thermo Fisher) connected to an Orbitrap Fusion Lumos mass spectrometer (Thermo Fisher). Solvent A was 0.1% formic acid in water, and solvent B was 0.1% formic acid in 80% acetonitrile. Ions were delivered to the mass spectrometer using a Nanospray Flex source operating at 2 kV. Peptides were eluted at a flow rate of 300 nL/min using a multi-step gradient that started at 3% B for 2 min, increased to 10% B over 7 min and to 38% B over 152 min, and then ramped to 90% B over 6 min, where it was held for 4 min to wash the column. The gradient returned to starting conditions over 2 min, and the column was re-equilibrated for 7 min, for a total run time of 180 min. The Fusion Lumos was operated in data-dependent mode, acquiring a full MS1 scan followed by MS2 scans within a 3 s cycle. Full scans were acquired over a range of 375–1400 *m/z* at a resolution of 120,000 (at *m/z* 200), with an automatic gain control (AGC) target of 4 × 10^5^ and a maximum injection time of 50 ms. Precursors with charge states of 2–5 were isolated with a 1.1 *m/z* window and fragmented by collision-induced dissociation (CID) at a collision energy of 30%. MS2 scans were acquired in the ion trap at the rapid scan rate, with a maximum injection time of 35 ms and an AGC target of 1 × 10^4^. Dynamic exclusion was set to 45 s.

#### Data analysis

Raw data were searched using the SEQUEST search engine within Proteome Discoverer version 1.4 (Thermo Fisher) against the UniProt *Saccharomyces cerevisiae* reference proteome (UP000002311_559292; downloaded January 2018). Trypsin was specified as the enzyme, allowing up to two missed cleavages, with mass tolerances of 10 ppm for MS1 and 0.6 Da for MS2. Carbamidomethylation of cysteine was set as a fixed modification, and oxidation of methionine, ^13^C_6_ labeling of lysine, and ^13^C_6_ labeling of arginine were set as variable modifications. False discovery rates were controlled using Percolator, and peptides with a *q*-value greater than 0.01 were removed. SILAC quantitation was performed using the Precursor Ions Quantifier node with default settings, with heavy and light abundances for each identified peptide calculated from the extracted ion chromatogram peak areas of the corresponding precursor ions.

For each peptide, heavy (H) and light (L) abundances were used to calculate the fraction unlabeled, L/(H + L), at each time point. To determine the clearance rate constant (*k*_clr_) at the protein level, fraction-unlabeled measurements for all peptides and time points mapped to a given protein were combined into a single aggregated kinetic plot. Protein clearance was modeled as a first-order kinetic process, and kinetic plots were fitted to the following single-exponential function by non-linear least-squares regression using the Levenberg–Marquardt algorithm:

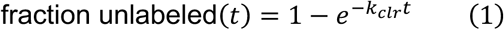

where *t* is the chase time and *k*_clr_ is the rate constant for cellular protein clearance resulting from degradation (*k*_deg_) and dilution by cell division (*k*_div_):

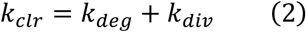

Degradation rate constants (*k*_deg_) were obtained by subtracting the cell division rate constant (*k*_div_) from the measured *k*_clr_ values, and were converted to protein half-lives using the following equation:

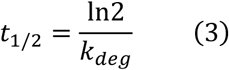

#### Gene Ontology (GO) term analysis

Proteins with high and low clearance were defined as having log_2_*k_clr_* > 0.5 and log_2_*k_clr_* < -0.5, respectively, setting the false discovery rate (FDR) cutoff at 0.05. The lists generated were assessed for GO term enrichments using the “Biological Process” or “Cellular Component” option included in the clusterProfiler package within RStudio.

### RNA extraction, RNA-seq and data analysis

Total RNA was extracted from 1 OD_600_ of cells using the MasterPure Yeast RNA Purification Kit (Biosearch Technologies) based on the manufacturer’s protocol. Samples were sent to Novogene for RNA quality control, mRNA library preparation following poly-A enrichment, and sequencing on NovaSeq PE150 platform. Indexes of the *Saccharomyces cerevisiae* reference genome (R64-3-1 downloaded from SGD) were built using STAR (v2.7.3a). Mapping of paired-end reads to the reference genome was also performed by STAR. To count the number of reads mapped to each gene, featureCounts from Subread package (v1.6.3) was used. Differential gene expression analysis was performed by DESeq2 (v1.38). Log_2_ fold changes and *p*-values adjusted using the Benjamini and Hochberg’s approach for controlling the False Discovery Rate (FDR) were obtained and used to generate volcano plots in R. Raw RNA-seq data from this study have been deposited to the Gene Expression Omnibus under accession number GSE353672.

Differentially regulated genes (|log2 fold change| > 0.5, *p_adj_* < 0.05) between WT and *Δpbp1* at indicated conditions were subjected to Gene Ontology (GO) enrichment analysis using the clusterProfiler R package.

### Yeast cell lysate preparation

5 OD_600_ of yeast in logarithmic phase was collected and spun at 4,000*xg* for 3 min. Pellets were resuspended in 800 µL 20% trichloroacetic acid (TCA) for quenching and kept on ice for 10 min prior to centrifugation at 21,000*xg* at 4°C for 2 min. Supernatants were aspirated and pellets were snap-frozen in liquid nitrogen and subsequently stored at -80°C until ready for processing.

Cell pellets were washed with ice-cold acetone twice before cell lysis. To each sample, ∼150 µL of glass beads and 240 µL of urea lysis buffer (6 M urea, 50 mM Tris-Cl, pH 6.8, 1 mM EDTA, 1% (w/v) SDS, supplemented with 2X protease inhibitor cocktail mix (Roche), 10 µM leupeptin, 1 µM pepstatin, 1 mM sodium orthovanadate, and 1 mM PMSF) and were added. Bead-beating was performed thrice, with each cycle consisting of 1 min on beating/2 min off cooling on ice. Samples were incubated at 65°C for 10 min and then centrifuged at 21,000*xg* at 4°C for 10 min. Supernatants were transferred to a fresh tube, and protein quantification was done using the Pierce^TM^ BCA Protein Assay Kit (Thermo Fisher).

### Immunoblotting

Samples with equal protein amounts (10-50 µg, depending on the type of material) reconstituted in 1X reducing sample buffer were heated at 65°C for 10 min and resolved on NuPAGE Bis-Tris gels (4-12%). Immunoblot analyses followed a 90-min transfer onto nitrocellulose (Bio-Rad). Membranes were blocked in 5% (w/v) nonfat milk in 1X TBST, gently rocked with primary antibody for an hour at room temperature or overnight at 4°C and washed three times with 1X TBST. This was followed by incubation with secondary antibody conjugated to horseradish peroxidase for 45 min at room temperature and three subsequent washes in 1X TBST. Immunoreactive bands were detected using the SuperSignal West Pico or Femto Maximum Sensitivity Substrate (Thermo Fisher), and images were captured with the ChemiDoc system (Bio-Rad). Images were cropped in Adobe Photoshop and assembled in Adobe Illustrator.

Primary antibodies used for this study were as follows: anti-Cox1p (Abcam), anti-Cox2p (Abcam), anti-Cox3p (Abcam), anti-Cox4p (Baile et al., 2013), anti-Atp2 (Maccecchini et al., 1979), Por1p (Abcam), anti-G6PD (Sigma-Aldrich) anti-FLAG (Cell Signaling Technology), anti-GFP (Millipore Sigma), and anti-RFP (Proteintech).

### Metabolite quantifications

Extraction of metabolites was carried out as previously detailed (Liu et al., 2021b). Metabolite measurements were acquired via LC-MS/MS. Reversed-phase chromatography was performed to separate metabolites on Nexera X2 LC-30AD HPLC (Shimadzu) using an ACE 3 C18-PFP HPLC column (150 mm x 4.6 mm) (Mac-Mod, USA). Column temperature was 30°C, sample injection volume was 5 µL, and flow rate was set to 0.5 mL/min. Accordingly, 0.1% (v/v) formic acid in water and 0.1% (v/v) formic acid in acetonitrile were utilized as mobile phases A and B. The following was the gradient condition applied for a total run time of 30 min: 0-2 min, 5% B; 5-16 min, 90% B; 17 min, 5% B; 30 min: 5% B. Detection of metabolites was done on SCIEX QTRAP 6500+ coupled to an electrospray ion (ESI) source, used separately in the positive and negative modes, via scheduled Multiple Reaction Monitoring (MRM). Instrument configuration settings were the following: Ion source gas 1, 40 psi; Ion source gas 2, 45 psi; Curtain gas: 45 psi; Source temperature: 550°C; Ion spray voltage, +5500 V and -4500 V. Analyst 1.7.2 was used to control the system. Peak profiling was performed in MultiQuant (SCIEX), with peak area used for metabolite quantification. Data was normalized to total ion count.

### Growth assays

For determining the effect of elesclomol (ES) (Selleck Chemicals) supplementation on growth, overnight cultures in lactate-containing media (SCL) were diluted with fresh media containing 20 nM ES or DMSO to OD_600_ ∼ 0.2 and allowed to grow to mid-log phase. Cultures were then diluted to OD_600_ = 0.1 with the same medium they were in, and 100 µL of cultures were dispensed per well of a 96-well plate, with replicates. Using the SPARK multimode plate reader (Tecan), the plate was incubated at 30°C with shaking, and OD_600_ was measured every 30 min.

For comparing growth rates in different carbon sources, overnight culture in glucose-containing medium (SCD) was diluted in the same medium and grown to mid-log phase. Cells were then pelleted, washed twice with the media for the switch, then resuspended in that final media to an OD600 = 0.1. OD_600_ was measured at 1.5, 3 and 6 h post-switch.

For spotting assays, cultures were grown overnight in SCD and equal amounts were serially diluted, spotted on SCD or SCL plates, and incubated at the indicated temperature for the indicated duration.

### Metal quantification

For metal analysis, inductively coupled plasma mass spectrometry (ICP-MS) was performed at the Iron and Heme Core Facility at the University of Utah. 150 OD_600_ of yeast grown in the indicated media were harvested and washed twice in metal-free water (TraceSELECT^TM^, for trace analysis, Fisher Scientific). Cell lysates were digested overnight at room temperature in a 5:1 mixture of nitric acid (OPTIMA grade, 70%, Fisher Scientific) and ultrapure hydrogen peroxide (ULTREX II, 30%, Fisher Scientific). This was followed by heating at 95°C until dry, and overnight resuspension in 2% nitric acid. The next day, internal standards in 2% nitric acid were added to the completely resuspended samples prior to analysis in an Agilent 7900 ICP-MS. Metal concentrations were normalized to protein concentration.

### Enrichment of Pbp1 granules

Pbp1 granule enrichment was based on a published protocol for purification of yeast stress granule cores by differential centrifugation (Jain et al., 2016). The stress granule core-enriched fraction from untagged or GFP-tagged Pbp1 strains grown in glucose- or switched to lactate-containing media for 0.75 h was diluted and used for affinity purification with GFP-Trap magnetic agarose beads (Chromotek). Bead equilibration was done by washing 30 µL of beads slurry with ice-cold lysis buffer (50 mM Tris-Cl, pH 7.4, 100 mM potassium acetate, 2 mM magnesium acetate. 0.5% (v/v) NP-40, 0.5 mM DTT, 50 µg/mL heparin. 1:5000 antifoam B, 0.1 U/µL RNAseIn Plus, 1 mM PMSF, 2x protease inhibitor cocktail mix (Roche)) three times. Immunoprecipitation was performed for 1.5 h at 4°C, with end-to-end tumbling. Samples were centrifuged at 500*xg* for 1 min. Flow-through was collected by using a magnetic rack. Beads were washed thrice with lysis buffer, followed by one short wash with lysis buffer with 2 M urea, one wash with lysis buffer with 300 mM potassium acetate, and three additional washes with lysis buffer without protease inhibitors. Washed beads were divided so that a portion was added with 1X reducing sample buffer, boiled for 10 min at 95°C for elution, and used for immunoblotting and silver staining (Thermo Fisher). Another portion was used for proteomics analysis.

### Identification of proteins that co-elute with Pbp1 granules by mass spectrometry

For the LC-MS/MS analysis, the residual liquid was removed from beads and 50 µL of 2 M urea in 100 mM Tris-HCl was added. 2 µL of 500 mM Tris(2-carboxyethyl)phosphine hydrochloride (Sigma-Aldrich) was added for disulfide bond reduction, and samples were incubated for 30 min at RT. 2 µL of 500 mM iodoacetamide (Sigma-Aldrich) was then added, and samples were incubated for 30 min at RT in the dark. The liquid was removed from the vials, 1 µg mass-spec grade trypsin (Pierce) in 80 µL of 100 mM Tris-HCl was added, and samples were incubated at 37°C overnight. Following solid-phase extraction cleanup with an Oasis HLB µelution plate (Waters), the resulting peptides were reconstituted in 2% (v/v) acetonitrile (ACN) and 0.1% trifluoroacetic acid in water. Samples were injected onto a 75 µm i.d., 15-cm long EasySpray column (Thermo Fisher) and eluted with a gradient from 0-28% buffer B over 90 min. Buffer A contained 2% (v/v) ACN and 0.1% formic acid in water, and buffer B contained 80% (v/v) ACN, 10% (v/v) trifluoroethanol, and 0.1% formic acid in water. Samples were injected onto a Thermo Q Exactive HF mass spectrometer coupled to a Thermo Vanquish Neo nano liquid chromatography system. The mass spectrometer operated in positive ion mode with a source voltage of 2.5 kV and an ion transfer tube temperature of 300°C. MS scans were acquired at 120,000 resolution in the Orbitrap, and up to 20 MS/MS spectra were obtained in the ion trap for each full spectrum acquired using higher-energy collisional dissociation (HCD) for ions with charges 2-8. Dynamic exclusion was set for 20 s after an ion was selected for fragmentation.

Raw MS data files were analyzed using Proteome Discoverer v.3.0 (Thermo Fisher), with peptide identification performed using Sequest HT searching against the *Saccharomyces cerevisiae* reviewed protein database from UniProt (6648 sequences, downloaded July 20, 2025). Precursor and fragment tolerances of 10 ppm and 0.02 Da were specified, and up to three missed cleavages were allowed. Carbamidomethylation of Cys was set as a fixed modification, with oxidation of Met set as a variable modification. False-discovery rate (FDR) cutoff was 1% for all peptides. Peaks were detected using the Minora Feature Detector within Proteome Discoverer, and peptide peak intensities were used for peptide quantitation. The sum of peak intensities for all peptides matched to a protein was used as protein abundance values.

### Fluorescence microscopy

Images were acquired with an LSM980 (Carl Zeiss) equipped with an Airyscan detector and a 100x oil-immersion objective (Carl Zeiss, Plan Apochromat, NA 1.40). The ZEN software (Carl Zeiss) was used for acquisition and post-acquisition processing (LSM Plus or Airyscan processing). Further processing was carried out in Fiji (Schindelin et al., 2012). For each channel, brightness and contrast were adjusted uniformly across samples. Images were presented as single planes or as maximum intensity projections.

### Time-lapse imaging

Time-lapse imaging was performed at 30°C with the CellASIC ONIX2 Microfluidic System (MilliporeSigma). Yeast cells were grown in SCD to mid-log phase (OD_600_ ∼0.4-0.6) and loaded into a CellASIC ONIX microfluidic plate (Y04C-02; MilliporeSigma). Cells were allowed to recover by providing a continuous supply of fresh SCD at 1 psi (6.7 kPa) for 20 min. Rapid media switch from SCD to SCL was carried out by perfusion at 5 psi (34.5 kPa) for 2 min. End of perfusion was set as time 0. Images were acquired starting at time 0 and then every 10 min up to 40 min. The lowest possible laser power was used for imaging to minimize photodamage.

### Split-Venus reporter system

A strain with Pbp1 endogenously tagged at either the N- or C-terminus with the N-terminal fragment (VN) of Venus, a YFP variant (ref), was mated with a strain bearing either Tom70 or Pab1 endogenously tagged with the C-terminal fragment (VC) of Venus at the C-terminus. Tetrad dissection was then performed to obtain VN-Pbp1 x Tom70-VC, Pbp1-VN x Tom70-VC, and VN-Pbp1 x Pab1-VC. Correct insertion was verified by colony PCR. Strains were imaged by confocal fluorescence microscopy under the conditions specified.

### Polysome profiling

Polysome profiling was performed as previously detailed (Liu et al., 2021a). Per sample, 200 mL of yeast culture were added with cycloheximide (0.1 mg/mL) to halt translational elongation. Ice pellets (2g/10 mL culture) were subsequently added to the culture to quickly chill cells prior to incubation on ice for 5 min. Cells were spun down at 4,000*xg* for 5 min at 4°C. Pellets were snap-frozen in liquid nitrogen then stored at -80°C until processing.

For cell lysis, cell pellets were first washed twice with 2 mL polysome extraction buffer (PEB; 20 mM Tris-Cl, pH 7.5, 140 mM KCl, 5 mM MgCl_2_, 0.1mg/mL cycloheximide, 1% (v/v) Triton X-100, 0.5 mM DTT), followed by resuspension in 0.5 mL PEB. Glass beads were added to the samples and three rounds of bead beating (30 s on beating/2 min off cooling on ice) was performed. Lysates were clarified by centrifugation at 8,000xg for 5 min at 4°C. Concentrations of the resulting supernatants were measured by absorbance at 260 nm (A_260_). Sucrose gradients of 10-50% (w/v) were prepared in PEB without Triton X-100 using the BIOCOMP Gradient Station *ip*. Per sample, 1 A_260_ of cell lysate was layered on top of each sucrose gradient, followed by centrifugation at 41,000xg for 2 h at 4°C. BIOCOMP Gradient Station *ip* was used to record polysome profiles by measuring A_260_. Collected fractions were subjected to ethanol precipitation and overnight incubation at -20°C. Centrifugation 21,000xg for 20 min at 4°C was performed, and the pellets were wash with 70% ethanol. After another round of centrifugation, pellets were air-dried the resuspended in 1X reducing sample buffer for downstream SDS-PAGE and immunoblotting.

### Statistical analysis

Results are shown as means, with the error bar representing the standard error of the mean (SEM). One-way ANOVA or unpaired student’s t-test was used to evaluate statistical significance of differences between means (* or ^#^*p<0.05*, \*\**p<0.01*, \*\*\**p<0.001,* \*\*\*\**p<0.001*).

## ACKNOWLEDGMENTS

We thank the Tu lab members for helpful discussions, Dr. Andrew Lemoff (UTSW Proteomics Core Facility) for assistance with proteomics experiments, Dr. Hamid Baniasadi (UTSW Metabolomics Core Facility) for assistance with metabolomics, Dr. Hector Bergonia (University of Utah Iron and Heme Core Facility) for the ICP-MS metal analysis, Dr. Steven M. Claypool (Johns Hopkins University) for the Atp2 and Cox4 antibodies, and Dr. Rico Gamuyao (UTSW) for critical reading of the manuscript. This work was supported by HHMI, NIH R35GM136370, and NIH R01NS115546 to B.P.T. and R35GM119502 to S.G..

## AUTHOR CONTRIBUTIONS

Conceptualization: M.G.A and B.P.T; Methodology: M.G.A, Y-S.Y, S.G, B.P.T; Validation: M.G.A, B.M.S; Formal analysis and Investigation: M.G.A, Y-S.Y, B.M.S, S.G; Data curation: M.G.A and S.G; Writing—original draft: M.G.A and B.P.T; Writing—review and editing: M.G.A, B.S, Y-S.Y, S.G, B.P.T; Visualization: M.G.A, S.G, and B.P.T.; Supervision, Project administration, and Funding acquisition: B.P.T.

---

**Fig S1.**
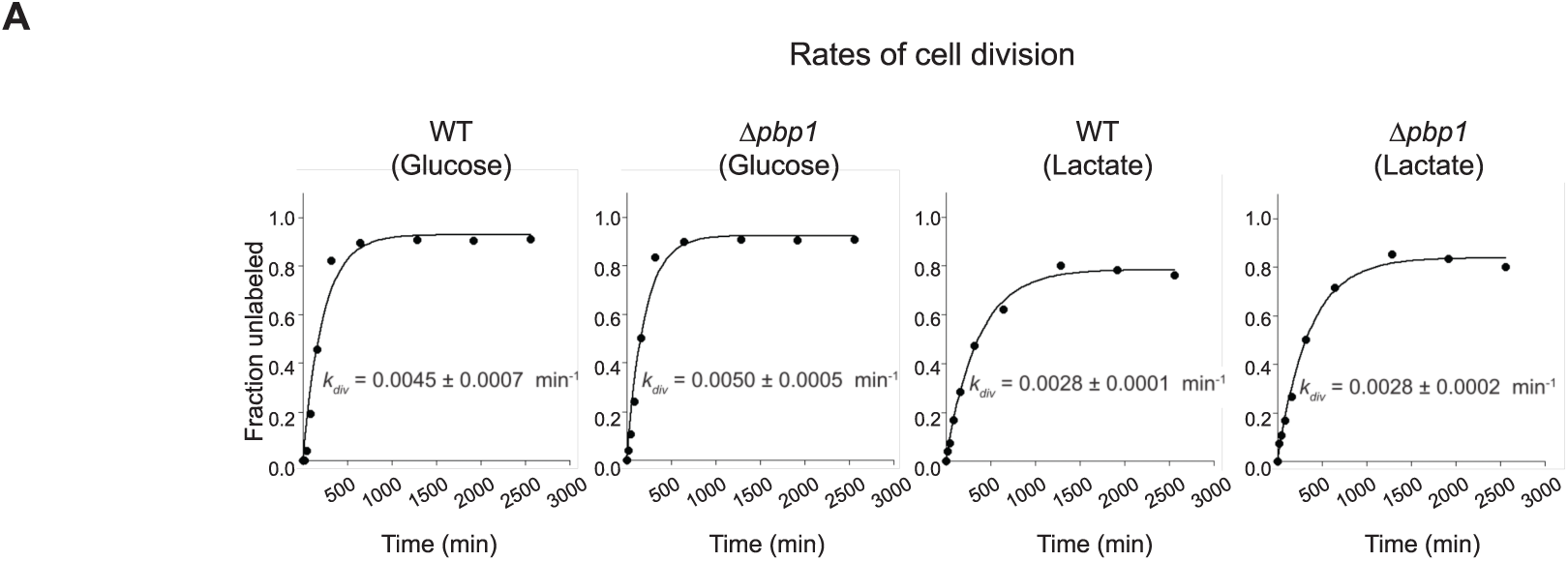
Similar rates of division in WT and *Δpbp1*. (A) Rates of cell division (*k_div_*) of WT and *Δpbp1* calculated from curves of fraction unlabeled versus time of growth in glucose or lactate-containing media.

**Fig S2.**
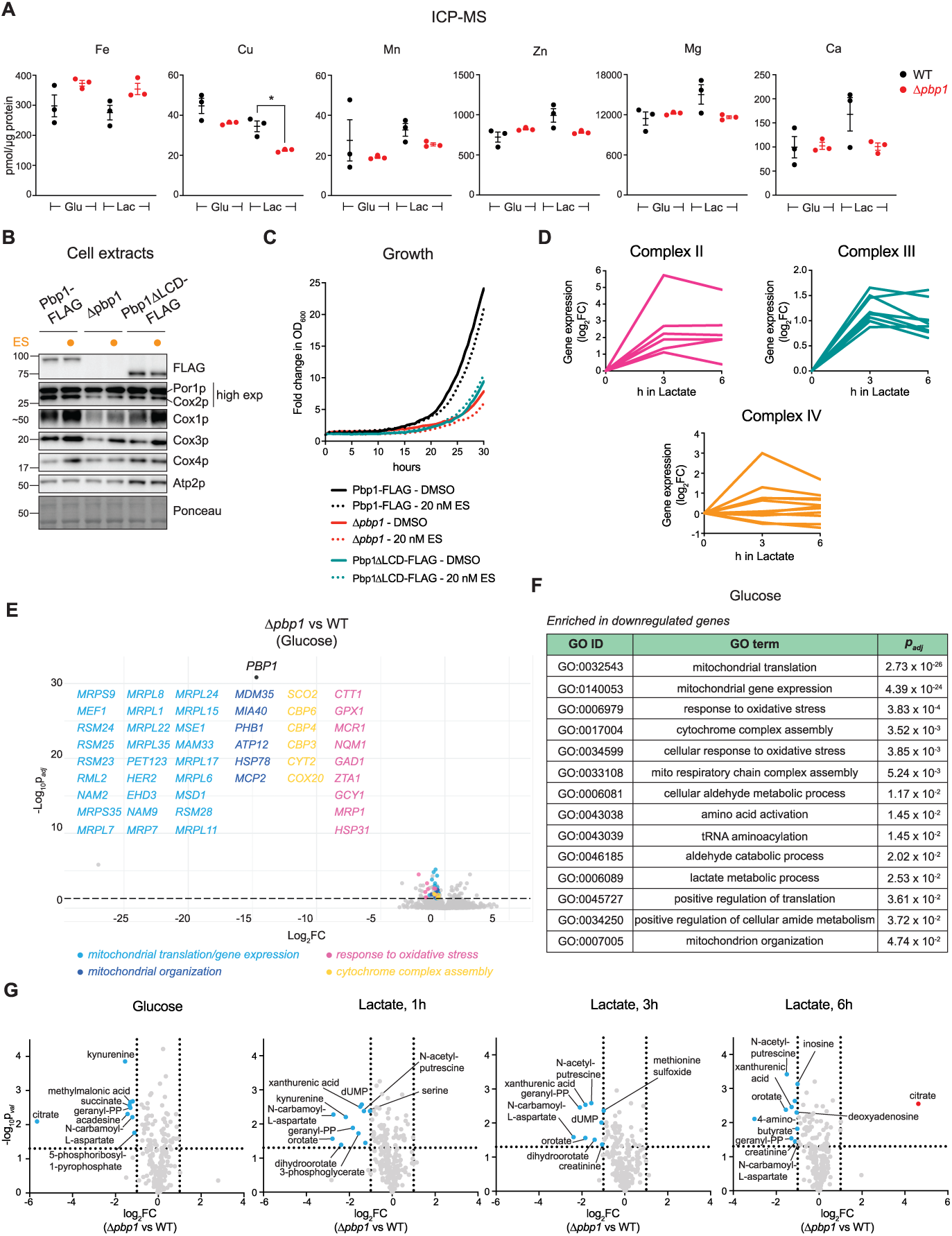
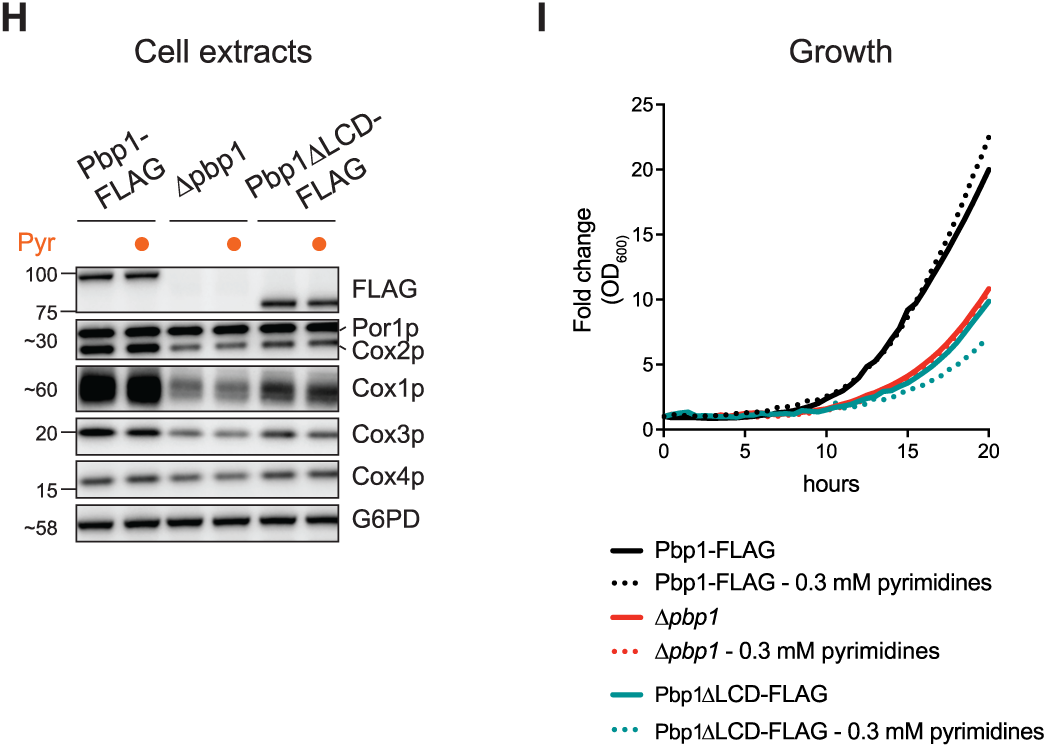
Additional differences in metal content, transcript abundances and metabolite levels between WT and *Δpbp1* cells. (A) Relative metal concentrations in WT and *Δpbp1* cells in grown glucose or switched to lactate for 6 h as determined by ICP-MS. Data are mean ± SEM, *n=3* biological replicates. (B) Immunoblotting for select mitochondrial proteins in cell extracts from the indicated strains grown in glucose and switched to lactate with or without the copper ionophore elesclomol (ES, 20 nM) for 6h. Ponceau stain served as a loading control. (C) Growth curves of the indicated strains in lactate-containing medium supplemented with 20 nM elesclomol (ES) or DMSO vehicle. Data presented are representative of three independent experiments. (D) Line plots showing induction of mRNAs encoding different subunits of the respiratory complex II, III and IV based on RNA-seq data. (E) Transcriptomic analysis of *Δpbp1* compared to WT cells grown in glucose-containing media. Subsets of differentially expressed genes are indicated. (F) Gene Ontology (GO) enrichment analysis of genes downregulated in *Δpbp1* versus WT cells grown in glucose. (G) Steady-state metabolite concentrations in WT and *Δpbp1* cells grown in glucose- or switched to lactate-containing media for the indicated durations obtained by LC-MS/MS. (H)Immunoblotting for select mitochondrial proteins in cell extracts from the indicated strains grown in glucose and switched to lactate with or without pyrimidine supplementation (Pyr, 0.3 mM) for 6h. G6PD served as a loading control. (I) Growth curves of the indicated strains in lactate-containing medium supplemented with 0.3 mM pyrimidine mix. Data presented are representative of two independent experiments.

**Fig S3.**
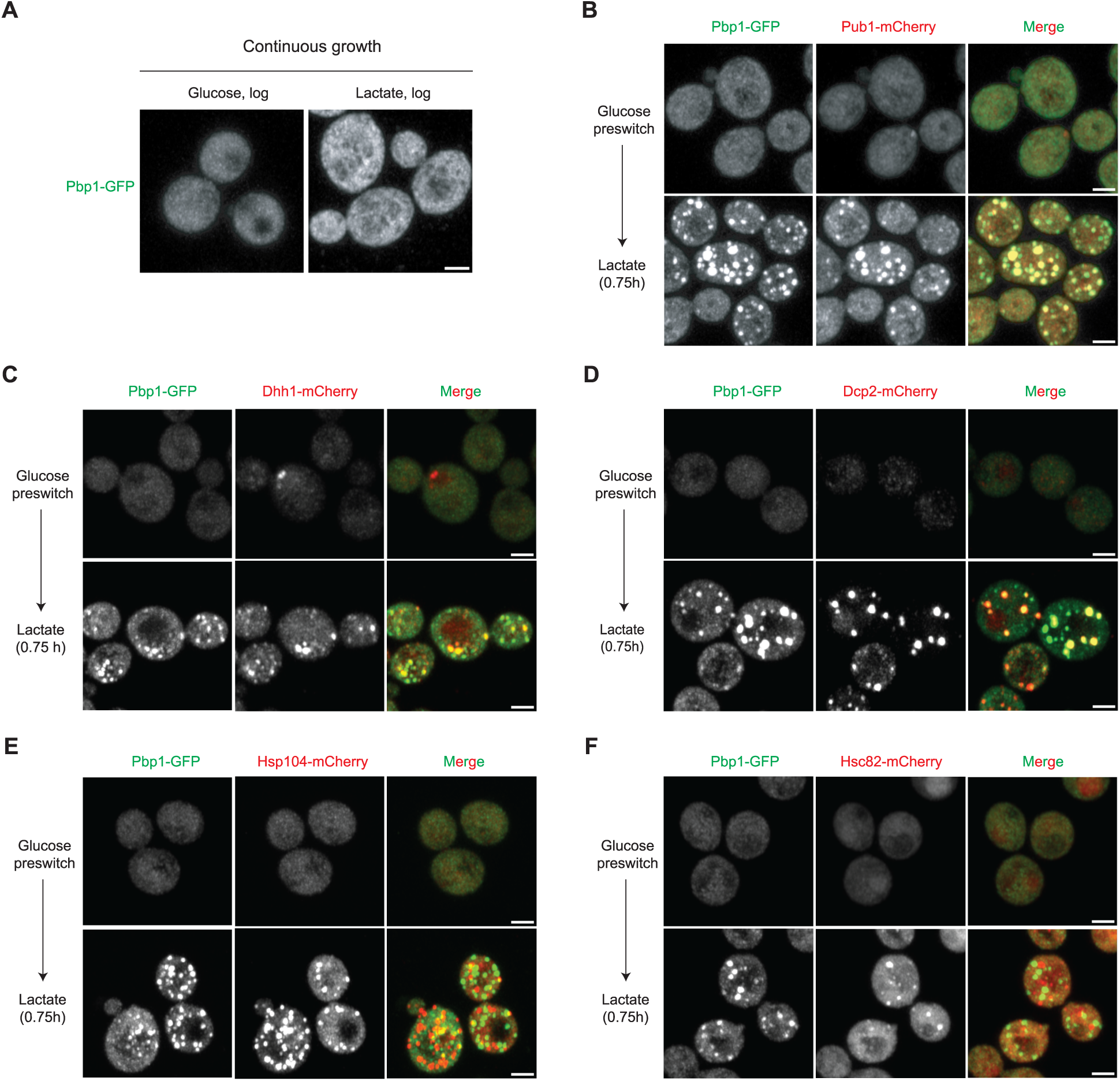
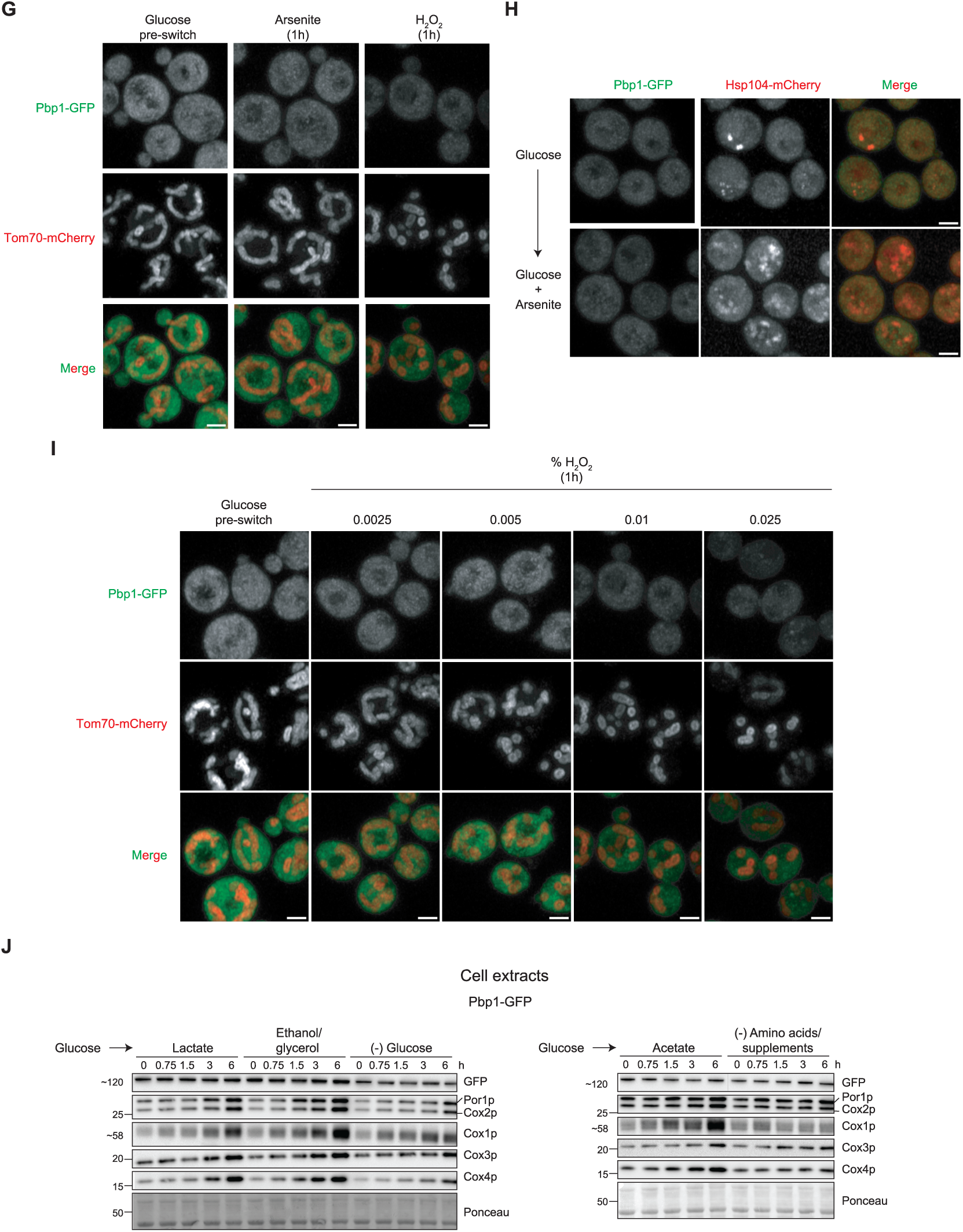
Localization of Pbp1-GFP with respect to markers of membraneless compartments and carbon source-driven differences in Pbp1-granule assembly and mitochondrial morphology. (A) Images of yeast expressing Pbp1-GFP in log phase. Distinct Pbp1-GFP foci were absent in cells inoculated in and continuously grown in glucose- or lactate-containing media. (B-F) Images of yeast expressing Pbp1-GFP and Pub1-mCherry (B), Dhh1-mCherry (P-body) (C), Dcp2-mCherry (P-body) (D), Hsp104-mCherry [protein quality control (PQC) compartment] (E), or Hsc82-mCherry (PQC compartment) (F). Cells were grown in glucose and switched to lactate for 0.75 h. (G) Cells expressing Pbp1-GFP and Tom70-mCherry grown in glucose-containing media were switched to media with 1 mM arsenite or 0.025% H_2_O_2_ for 1 h. (H) Cells expressing Pbp1-GFP and Hsp104-mCherry grown in glucose-containing media were switched to media with 1 mM arsenite for 1 h. (I) Cells expressing Pbp1-GFP and Tom70-mCherry grown in glucose-containing media were switched to media supplemented with increasing concentrations of H_2_O_2_ for 1 h. (J) Glucose-to-lactate switch and other glucose starvation conditions promote mitochondrial biogenesis. Immunoblotting was performed for select mitochondrial proteins in cell extracts from yeast expressing Pbp1-GFP switched from glucose to the indicated media. Ponceau stain served as a loading control. Images are presented as maximum intensity projections. Scale bar: 2 µ

**Fig S4.**
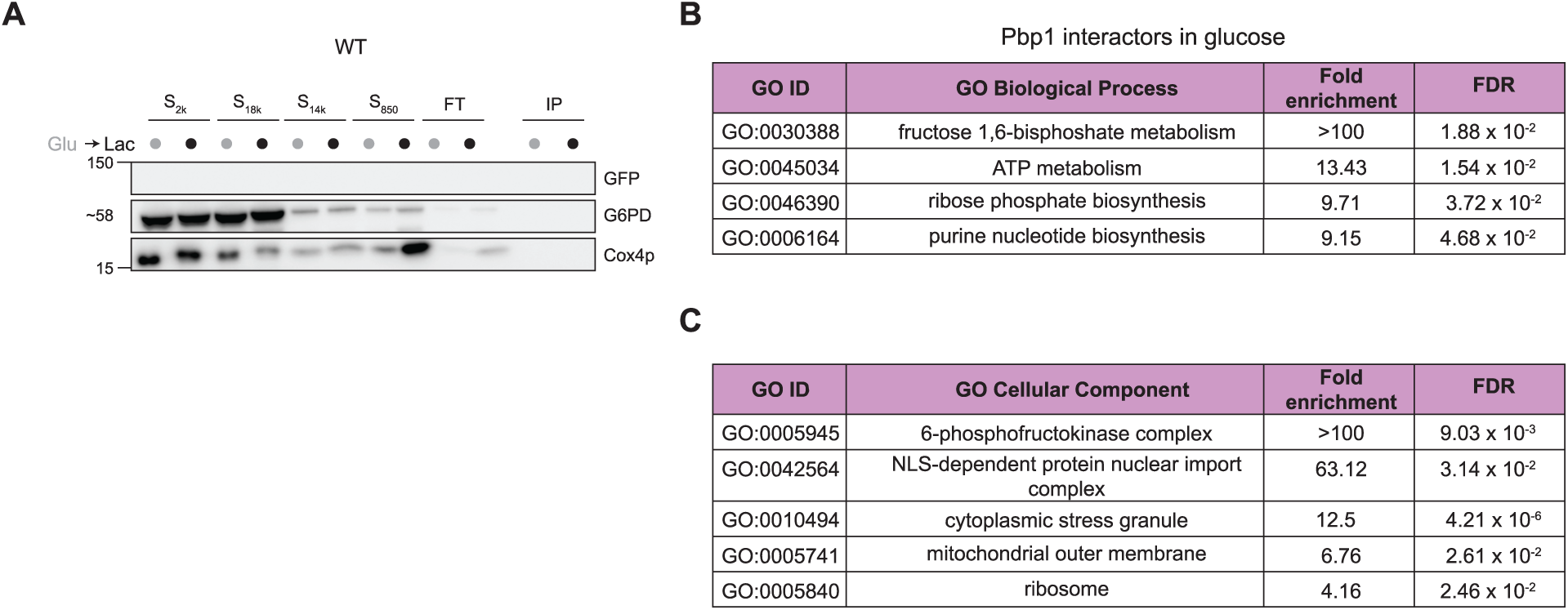
Pbp1-associated proteins in glucose. (A) Control immunoblot showing absence of GFP purification from cells with untagged Pbp1 grown in either media condition. G6PD and Cox4p served as soluble and membrane fraction controls, respectively. (B, C) Gene ontology (GO) analyses for biological processes (B) and cellular compartment (C) of Pbp1-GFP interactors enriched in glucose versus untagged Pbp1 control.

**Fig S5.**
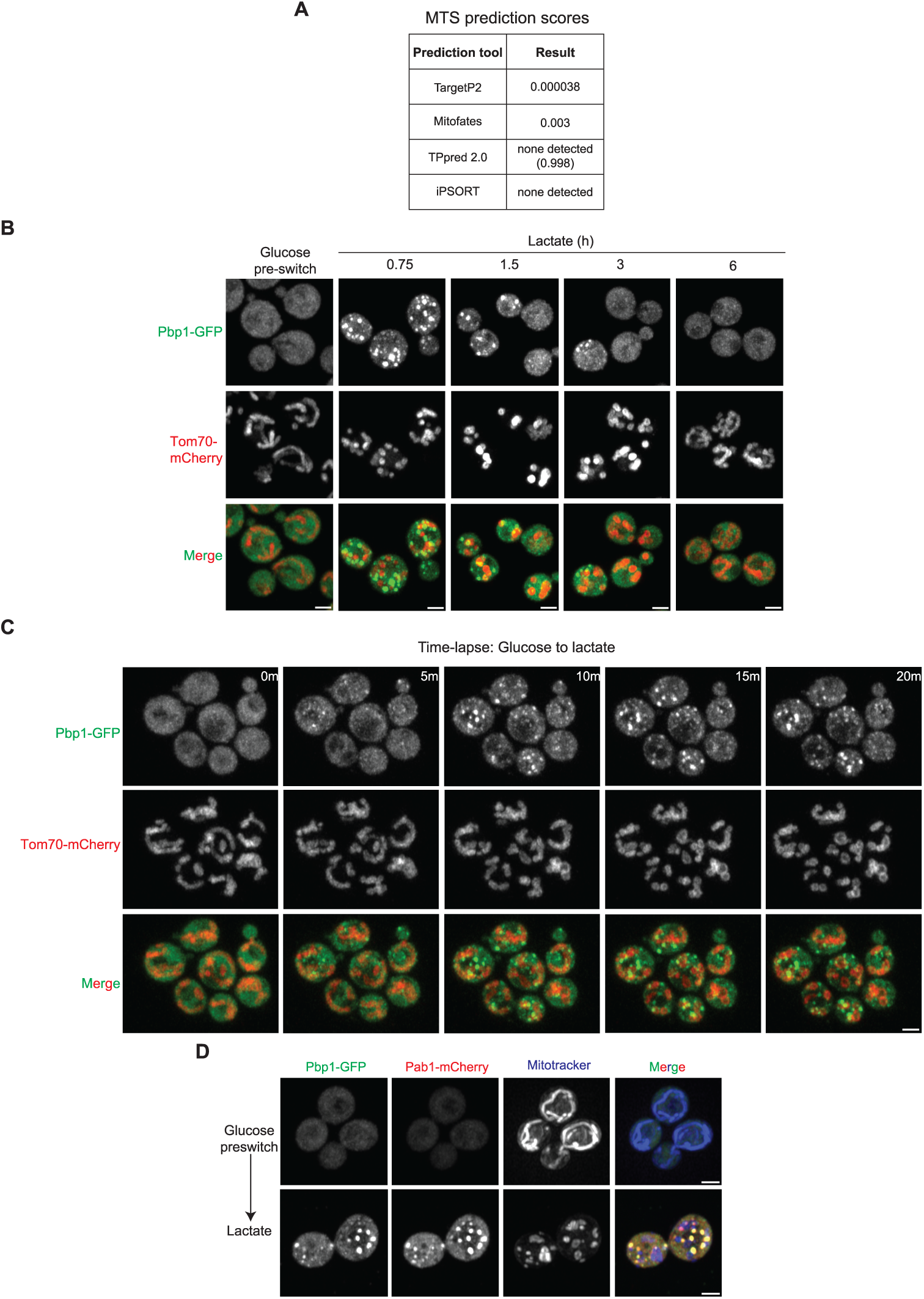
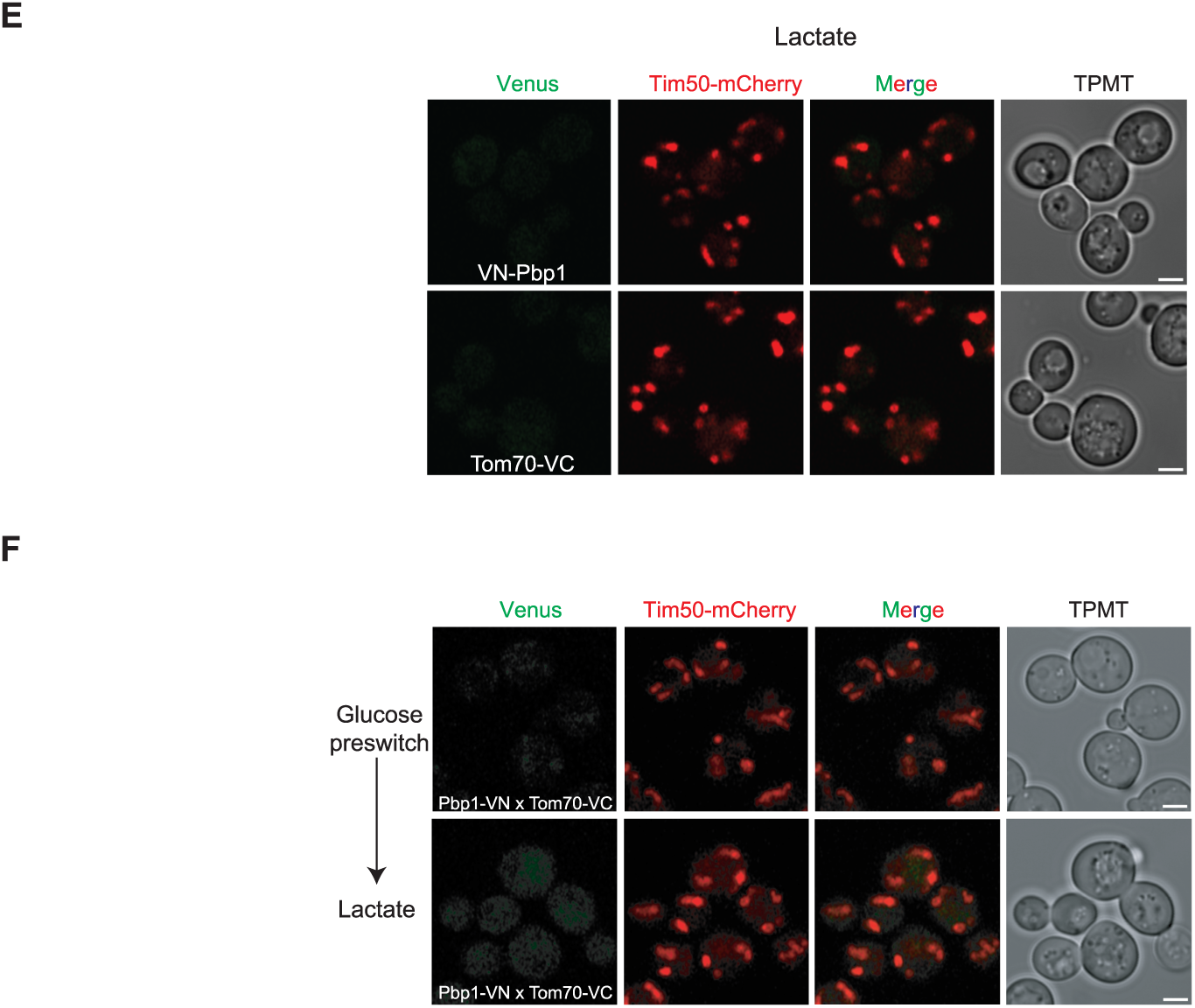
Relationship between Pbp1 granule assembly and mitochondrial membrane remodeling. (A) Mitochondrial targeting signal (MTS) prediction scores for Pbp1 using different tools. (B) Dynamics of mitochondrial morphology changes in relation to Pbp1 granule assembly or disassembly. Shown are images of yeast expressing Pbp1-GFP and Tom70-mCherry grown in glucose- or shifted to lactate-containing media for the indicated durations. (C) Time-lapse images depicting the early stages of Pbp1 granule assembly and mitochondrial fragmentation in cells expressing Pbp1-GFP and Tom70-mCherry. Images were acquired over 20 min. (D) Image showing colocalization of stress granules marked by Pab1-mCherry and containing Pbp1-GFP relative to the mitochondria visualized by Mitotracker. Cells were grown in glucose- or shifted to lactate-containing media for 0.75h. (E) Controls for the bimolecular fluorescence complementation (BiFC) assay. No signal was detected when Pbp1 tagged at the N-terminal with the Venus N-terminal fragment (VN-Pbp1) and Tom70 tagged at the C-terminal with the Venus C-terminal fragment (Tom70-VC) was expressed alone in cells shifted from glucose to lactate for 0.75h. (F) BiFC assay of cells co-expressing Pbp1 tagged at the C-terminal with the Venus N-terminal fragment (Pbp1-VN) and Tom70-VC and grown in glucose- or shifted to lactate-containing media for 0.75h. Tim50 is an inner membrane mitochondrial marker. Images are presented as maximum intensity projections. Scale bar: 2 µM

**Fig S6.**
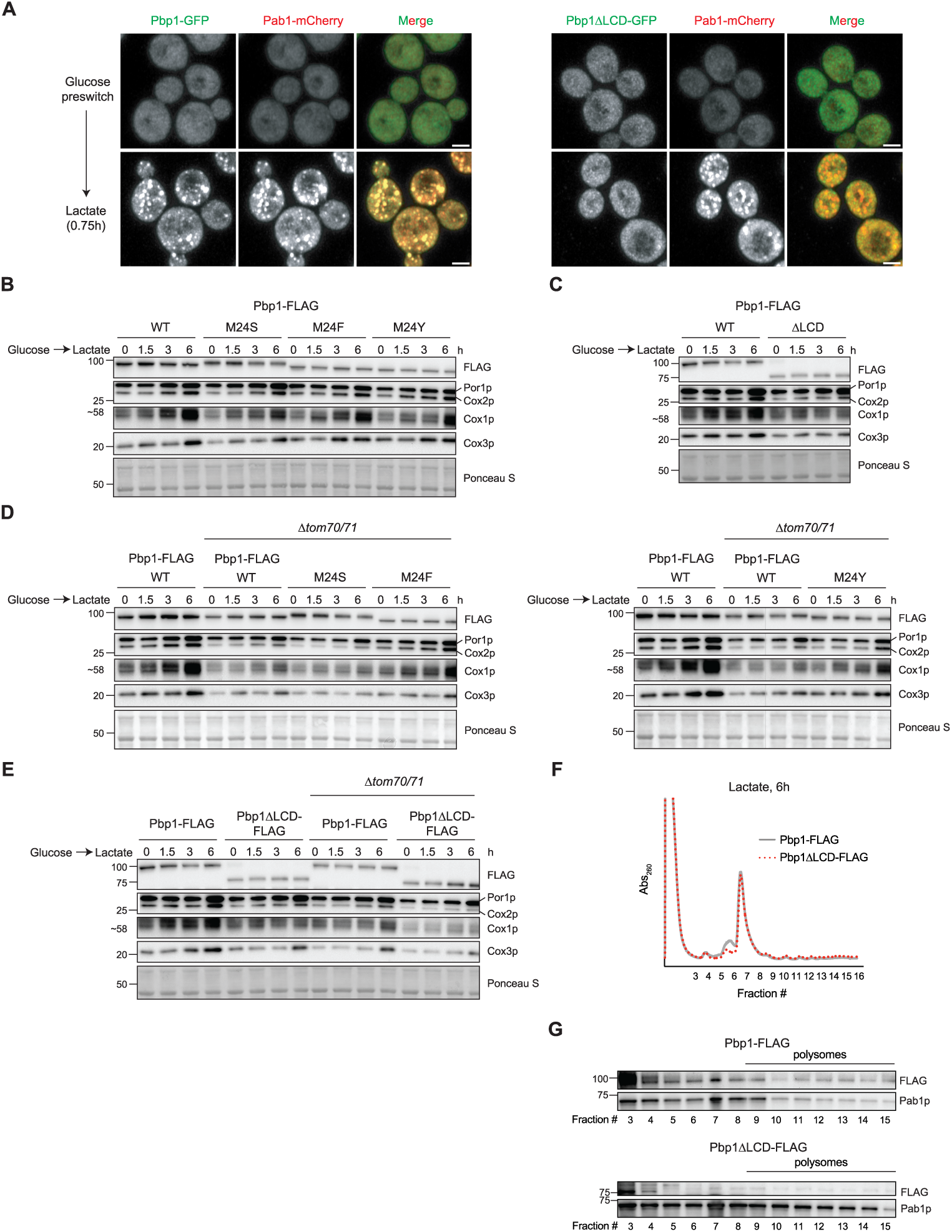
Mitochondrial biogenesis and polysome profiles in cells expressing Pbp1 variants. (A) Images of cells co-expressing Pbp1-GFP or Pbp1ΔLCD-GFP and Pab1-mCherry. Stress granule marked by Pab1-mCherry can still form even when Pbp1 is not recruited efficiently to the granule as in the case for the LCD truncation mutant. (B, C) Cox1-3 protein levels were reduced in Pbp1 M24S (B) and Pbp1ΔLCD (C) mutants 6 h post-lactate switch. Cox1-3 protein levels in Pbp1 M24F or M24Y mutants are comparable or increased compared to Pbp1 WT strain, respectively. Ponceau served as a loading control. (D, E) In the Δtom70/71 background, Cox1-3 protein levels were reduced in Pbp1 M24S (D) and Pbp1ΔLCD (E) and increased in Pbp1 M24F and M24Y (D) in lactate conditions compared to Pbp1 WT strain. (F) Polysome profile of cells expressing Pbp1-FLAG or Pbp1ΔLCD-FLAG grown in glucose and switched to lactate for 6h. (G) Immunoblot for Pbp1-FLAG or Pbp1ΔLCD-FLAG using fractions collected in (F). Pbp1-FLAG can be detected in polysome fractions but not Pbp1ΔLCD-FLAG. Pab1 is present in all fractions.

